# A cortical rate code for the identity and timing of sensory inputs

**DOI:** 10.64898/2026.12.28.777196

**Authors:** Robin M. Blazing, Emily N. Weingardt, Edmund Chong, Dmitry Rinberg, Kevin M. Franks

## Abstract

Information about a sensory stimulus is conveyed both by which neurons respond and by when they respond. How does cortex preserve both features of its input? We addressed this question in the olfactory system, where odors evoke distinct sequences of glomerular activation within each sniff. Using patterned optogenetics in awake mice, we independently varied the identity and respiratory phase of glomerular inputs. In the olfactory bulb, changing input phase primarily changed *when* neurons fired. In piriform cortex, it changed *which* neurons responded to the same input. Individual cortical neurons retained their preferred input phase across glomeruli but responded at input-specific rates. Respiration entrained spontaneous firing at different phases in different cortical neurons, predicting when each was most responsive to sensory input. Feedforward circuitry was sufficient to establish phase tuning, while cortical output distributed preferred phases across the respiratory cycle. In response to odors, how often a neuron fired depended on the odor, whereas when it fired depended largely on the neuron. Thus, cortical firing rates preserve both the identity and timing of sensory inputs, making temporal information available to downstream circuits without requiring them to track spike timing.

## INTRODUCTION

Individual neurons can convey information through both how often they fire and when they fire relative to an ongoing rhythm (*1–3*). In hippocampal place cells, for example, firing rate can encode running speed while spike phase relative to the theta rhythm encodes position (*4, 5*). As long as information remains encoded in spike phase, downstream circuits must have access to the underlying rhythm to interpret it (*6*). Transforming differences in spike timing into differences in firing rate would free subsequent circuits from this requirement. However, when firing rate and spike phase encode different variables, transforming phase into rate creates an ambiguity. A change in a downstream neuron’s firing rate could now reflect a change in either variable.

In the olfactory system, respiration both structures sensory input in time and provides a reference against which its timing can be measured (*7*). Within a single sniff, an odor can activate different glomeruli in the olfactory bulb (OB) tens to hundreds of milliseconds apart, generating an odor-specific sequence of glomerular activation (*8–10*). Individual mitral/tufted (M/T) cells, the principal output neurons of the OB, respond to different odors at different latencies and respiratory phases (*11–15*). Recovering the spatiotemporal pattern of glomerular activation therefore requires a downstream circuit to register both which glomeruli were activated and when within the respiratory cycle they were activated. Mice can discriminate optogenetically imposed changes in the relative timing of glomerular activation (*16*). They can also distinguish activation of the same sensory neurons at different phases of a sniff (*17*).

Individual M/T cells project to many neurons in piriform cortex (PCx), and individual PCx neurons receive convergent input from M/T cells associated with multiple glomeruli (*18*). Different odors activate distributed, overlapping ensembles of PCx neurons with little apparent spatial organization (*19, 20*). Although chemically related odors can evoke similar patterns of cortical activity (*21*), it has been difficult to identify a continuous dimension of odor space along which individual PCx neurons are systematically tuned.

Respiratory phase, however, provides a continuous dimension common to all glomerular inputs. PCx firing rates are sensitive to the relative timing of glomerular activation (*22*) and to the respiratory phase at which brief odor pulses are delivered (*23*). A common respiratory drive could make cortical neurons most responsive to inputs arriving at similar phases. Alternatively, if individual neurons were preferentially responsive at different phases, the same glomerular input could recruit different cortical ensembles depending on when it arrived. The resulting pattern of firing rates would convey information about input timing. However, these same firing rates must also convey information about which glomeruli were activated. How can the same population of cortical neurons represent both features in firing rates alone?

Odors evoke complex spatiotemporal patterns of glomerular activation, making it difficult to disentangle the contributions of input identity and respiratory phase to cortical activity. We therefore used patterned optogenetic stimulation to vary these two features independently while recording from the OB and PCx of awake mice. We asked whether a given glomerular input is most effective at different respiratory phases in different cortical neurons, and whether a given cortical neuron is most responsive to different glomerular inputs at the same respiratory phase.

## RESULTS

### The same glomerular input recruits different cortical ensembles at different respiratory phases

We recorded extracellular spiking from mitral/tufted (M/T) cells in the olfactory bulb (OB) or from layer 2 neurons in piriform cortex (PCx) of awake, head-fixed mice expressing channelrhodopsin-2 in olfactory sensory neurons. We optogenetically activated small clusters of 3–5 glomeruli by delivering 20-ms light pulses to fixed locations on the dorsal OB (“spots,” Fig. 1A,B). We stimulated each spot 2,000 times in pseudorandom order, with pulses delivered every 300 ms, and then binned trials according to the respiratory phase at stimulation onset (Fig. 1C). Changing the timing of an input could change when responding neurons fire, which neurons fire, or both. To isolate the second, we counted spikes in the 300 ms following each stimulus, discarding information about when those spikes occurred.

**Figure 1.**
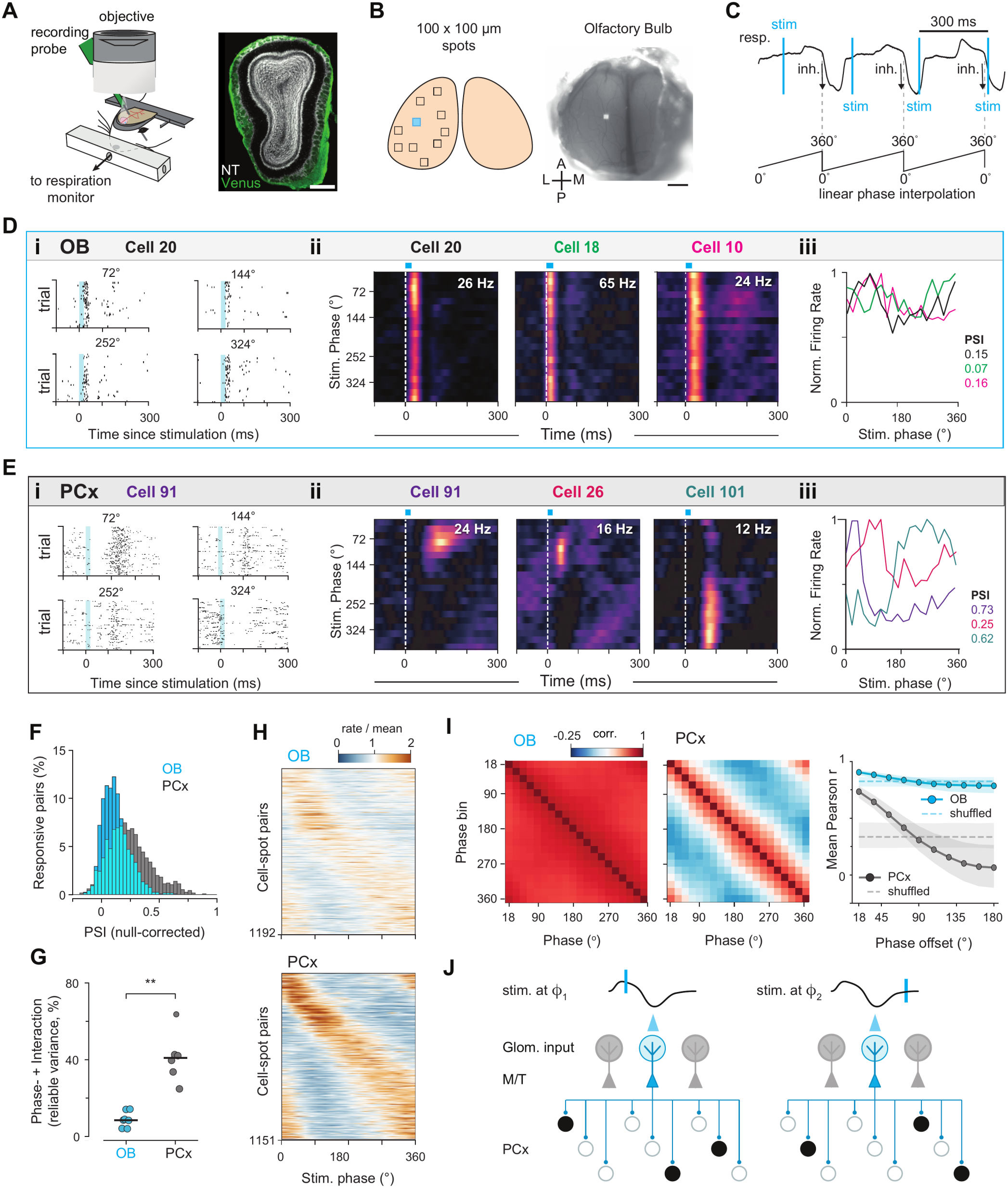
PCx neurons are tuned to the respiratory phase of their input. (**A**) Left, optogenetic stimulation of olfactory sensory neuron axon terminals on the dorsal OB, with extracellular recording and respiration monitoring in awake, head-fixed mice. Right, coronal section of the OB showing Venus expression in olfactory sensory neuron axons (green), counterstained with NeuroTrace (NT, white). Scale bar, 500 μm. (**B**) Left, positions of ten 100 × 100 μm stimulation spots on the dorsal OB. Right, dorsal view of the OB with one illuminated spot. A, anterior; P, posterior; L, lateral; M, medial. Scale bar, 500 μm. (**C**) Respiration (resp.) and light stimuli (stim, blue). Respiratory phase was assigned by linear interpolation between successive inhalation onsets (inh.). Stimuli were delivered every 300 ms, and responses were counted in the 300 ms after each stimulus. (**D**) Responses of three simultaneously recorded M/T cells to the same spot. (i) Spike rasters of cell 20 for stimulation in four phase bins (bin centers indicated); blue bar, 20 ms light pulse. (ii) Firing rate as a function of stimulation phase and time after stimulation for cells 20, 18 and 10; values give peak firing rate; blue square, light pulse. (iii) Normalized phase-tuning curves of the three cells, with null-corrected PSIs. The color scale of each heatmap runs from its lowest to its peak firing rate. (**E**) As in D, for three simultaneously recorded PCx neurons (cells 91, 26 and 101). (**F**) Distributions of PSIs for responsive M/T cell–spot pairs (cyan; n = 1,192 pairs, 351 neurons, 13 recordings, 7 mice) and PCx cell–spot pairs (gray; n = 1,151 pairs, 519 neurons, 6 recordings, 6 mice). PSI is the modulation depth of the first-harmonic fit to the 300 ms tuning curve, (max − min)/max, minus the median of a null in which phase bins were shuffled within trials (1,000 shuffles; Methods). Medians: M/T, 0.107 [0.086, 0.129]; PCx, 0.220 [0.190, 0.265]; p ≤ 0.002, two-stage bootstrap over experiments and cell–spot pairs. (**G**) Fraction of reliable response variance attributable to stimulation phase, including spot × phase interactions, estimated from odd–even trial cross-products of mean-normalized responses and pooled across neurons within each mouse. Dots, individual mice; horizontal lines, medians. OB, 8.5% (range 4.0–14.2%); PCx, 40.8% (24.8–63.6%); p = 0.0012, exact two-sided Mann–Whitney test, the smallest value attainable with 7 and 6 mice. (**H**) Phase-tuning curves of all responsive M/T (top; n = 1,192) and PCx (bottom; n = 1,151) cell–spot pairs, measured in a 60 ms window centered on each pair’s response latency and normalized to each pair’s mean firing rate across stimulation phases. Pairs were ordered using odd-trial curves by their first-harmonic preferred phase (phase-tuned pairs) or by the phase of the odd-trial maximum (untuned pairs); displayed curves were computed from even trials. Phase tuning was significant in 61.6% of M/T cell–spot pairs (734/1,192 [56.1, 67.2%]) and 74.5% of PCx cell–spot pairs (858/1,151 [68.2, 81.5%]). All 20 phase bins were occupied in both regions (minimum bin occupancy 2.7% and 3.1%; 5% expected under uniformity). (**I**) Left and center, correlation between population response vectors at each pair of stimulation-phase bins, in pseudopopulations of 200 M/T cells (OB) and 200 PCx neurons, averaged across spots. Right, mean correlation as a function of phase offset. Shading, 95% interval over 1,000 draws; dashed lines, floor obtained by shuffling phase bins within each neuron and spot. At 180°: OB, r = 0.785 [0.721, 0.835]; PCx, r = 0.065 [−0.113, 0.264]; p ≤ 0.002. (**J**) Schematic. The same glomerulus (blue) is activated at two phases of the respiratory cycle (stim. @ Φ1, Φ2). Its M/T cells contact the same PCx neurons in both cases, but the subset of those neurons that responds (filled circles) depends on the phase at which the input arrives.

M/T cells typically responded to stimulation of a given spot with a brief burst of spikes tightly locked to the stimulus (Fig. 1D). Varying the phase of stimulation shifted the timing of the burst within the respiratory cycle with little change in spike count. In the PCx, neurons were selectively responsive to inputs arriving at different phases. A stimulus delivered at one phase drove some neurons strongly and others barely at all. Exactly the same input, arriving at a different phase, drove a different set of neurons (e.g., cells 91 and 101, Fig. 1E).

We quantified phase tuning using the null-corrected modulation depth of each cell–spot pair’s tuning curve (phase selectivity index, PSI, fig. S1 and Methods). Median PSI was 0.107 [0.086, 0.129] in the OB (1,192 responsive pairs, 351 cells, 13 recordings, 7 mice) and 0.220 [0.190, 0.265] in the PCx (1,151 responsive pairs, 519 cells, 6 recordings, 6 mice, *p* ≤ 0.002, two-stage bootstrap, Fig. 1F). Brackets denote 95% confidence intervals throughout.

To assess the relative importance of input identity and timing in determining neuronal responses, we partitioned the reliable variance in each neuron’s response into components associated with spot identity, stimulation phase and their interaction. Together, phase and its interaction with spot identity accounted for only 8.5% of reliable response variance in the OB but 40.8% in the PCx (medians across mice; ranges 4.0–14.2% and 24.8–63.6%, respectively; *p* = 0.0012, two-sided Mann–Whitney test, Fig. 1G). This difference persisted after subtracting phase-matched blank responses (OB, 9.3%; PCx, 38.6%; p = 0.0012). Preferred stimulation phases spanned the respiratory cycle in both the OB and the PCx (Fig. 1H).

Preferred phases shifted gradually with breath duration, by an amount intermediate between that expected for tuning to respiratory phase and for tuning to time since inhalation (fig. S2). Phase tuning was robust to the method used to estimate respiratory phase and to stimulation with smaller spots approximating a single glomerulus (figs. S3 and S4). Responses were similar across mice (fig. S5).

We next asked how population activity changed with stimulation phase. We compared the patterns of spike counts in size-matched pseudopopulations of 200 M/T cells or PCx neurons. Even at opposite phases, M/T-cell spike counts remained highly correlated across neurons (r_180_= 0.785 [0.721, 0.835]). In the PCx, the correlation declined progressively with phase separation and approached zero half a cycle apart (r_180_= 0.065 [−0.113, 0.264], *p* ≤ 0.002, Fig. 1I). In the OB, changing the phase of an input primarily changed *when* neurons fired. In the PCx, it changed *which* neurons fired (Fig. 1J).

### PCx neurons multiplex glomerular identity and respiratory phase

Moving forward, we focused on the PCx. We asked whether a neuron’s preferred phase was determined by the identity of its glomerular input or was conserved across different inputs (Fig. 2A). In the 229 of 341 responsive neurons that responded to multiple spots (Fig. 2B), phase-tuning curves were similar across inputs, despite differences in response amplitude (Figs. 2C and D).

**Figure 2.**
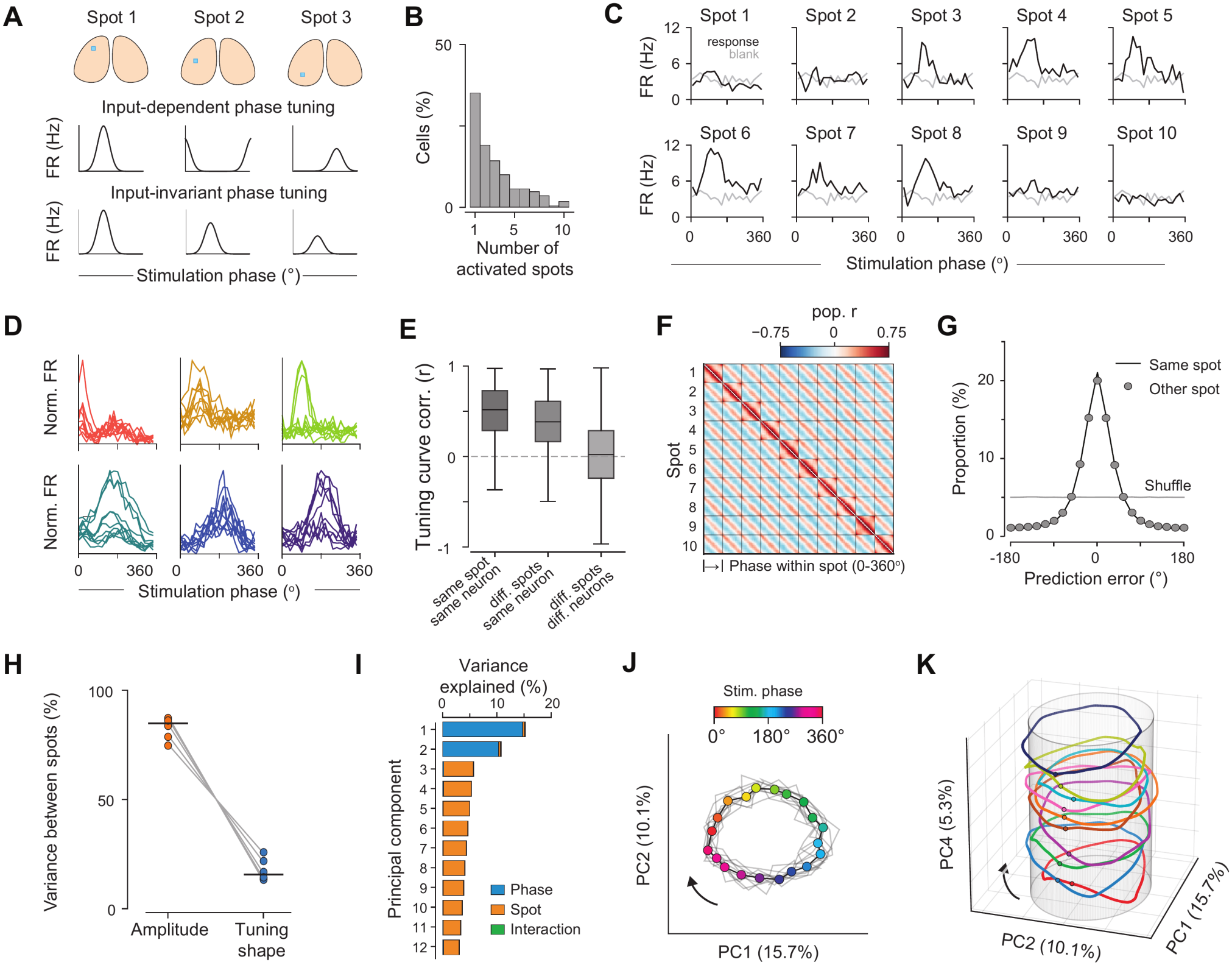
PCx represents input phase independently of input identity. (**A**) Schematic. With input-dependent phase tuning, a neuron prefers different phases for different spots. With input-invariant phase tuning, the preferred phase is the same for every spot, while response amplitude can differ. (**B**) Number of spots that significantly activated each responsive PCx neuron. 341/519 neurons responded significantly to at least one spot; 229 responded to more than one spot. (**C**) Phase-tuning curves of one example PCx neuron for each of the ten spots. Underlaid gray traces are from blank trials. Responses to spots 3–9 were significant; responses to spots 1, 2 and 10 were not. (**D**) Phase-tuning curves for all ten spots of six further neurons, one panel per neuron. Responses of each neuron were normalized to its largest evoked response. (**E**) Mean correlations between phase-tuning curves computed from independent halves of the trials for the same spot in the same neuron (reliability ceiling, 0.486 [0.437, 0.541]), different spots in the same neuron (0.378 [0.310, 0.462]), and different spots in different neurons of the same mouse (different-neuron control, 0.023). Across-spot correlations within neurons reached 78% [70, 87%] of the reliability ceiling and exceeded those across neurons (p ≤ 0.001, permutation of neuron identity within experiment, 1,000 permutations). n = 229 neurons responsive to at least two spots. CIs, bootstrap over experiments and then neurons (1,000 draws). Boxes, median and interquartile range; whiskers, 1.5 × interquartile range. (**F**) Correlation between PCx population response vectors for all spot × phase combinations. Blocks are spots; within each block, phase advances from 0° to 360°. Spot labels were permuted within each neuron (Methods). (**G**) Errors in decoding stimulation phase with classifiers tested on held-out trials from the spots used for training (same spot, black line) or on a withheld spot (other spot, circles). Gray line, shuffled phase labels. Mean absolute errors: 37.6°, 39.3° and 90.1°, respectively (200 neurons per draw, 200 draws). (**H**) Share of the variance between responses to different spots within a neuron attributable to differences in tuning-curve shape and to differences in response amplitude. Dots, individual mice, connected across the two components. Medians across mice: amplitude 84.8% (range 74.5–87.2%); tuning shape 15.2% (12.8–25.5%). (**I**) Reliable (cross-validated) variance in each of the first 12 principal components of PCx population activity, partitioned into stimulation phase (blue), spot identity (orange) and their interaction (green). Medians over 1,000 draws of 397 neurons. The phase × spot interaction accounts for 1.2% across PC1–PC12. (**J**) Population trajectory through stimulation phase in the PC1–PC2 plane, from held-out responses. Colored markers, mean across spots at each stimulation phase; gray lines, trajectories for individual spots; arrow, direction of phase. Axis labels give the share of reliable variance in the draw shown. Mean circularity across six mice, 0.62 [0.54, 0.74]. (**K**) Population responses to the ten spots (colors) in the space of PC1, PC2 and PC4. Phase advances around the circumference, while spots separate along PC4. Responses are 50-trial averages projected onto the axes of one cross-validated draw; arrow, direction of phase.

How similar were a neuron’s phase tuning curves for different inputs? We first estimated the reproducibility of phase tuning by correlating tuning curves constructed from independent halves of the trials for the same spot. Within a neuron, correlations between tuning curves for different spots reached 78% [70, 87%] of this reliability ceiling. By contrast, tuning curves for different spots in different neurons were essentially uncorrelated (r = 0.023; within versus across neurons, p ≤ 0.001, permutation test; Fig. 2E). The phase-dependent pattern of correlations between population responses to the same spot (Fig. 1I) persisted across different spots (Fig. 2F). And, a classifier trained to decode stimulation phase from all but one spot performed nearly as well on the withheld spot (mean error, 39.3° versus 37.6° for trained spots; shuffled labels, 90.1°; Fig. 2G). Thus, phase tuning is largely a property of the neuron rather than of its inputs.

How, then, was glomerular identity encoded? While tuning preferences were preserved, neurons’ phase tuning curves differed in amplitude. Differences in amplitude accounted for approximately 85% of the response variance across spots, and differences in tuning curve shape for the remaining 15% (medians across mice, ranges 74.5–87.2% and 12.8–25.5%, respectively; Fig. 2H).

A larger response in a single neuron could reflect activation of stronger glomerular input or activation of the same input at a more favorable phase. Could the pattern of firing rates across the population of neurons distinguish these possibilities? We used principal component analysis (PCA) to identify the dominant dimensions of variation in population firing rates. For each principal component, we quantified the contributions of spot identity, stimulation phase and their interaction to the variance. Stimulation phase dominated the first two principal components, whereas spot identity accounted for most of the variance along subsequent components. Their interaction accounted for just 1.2% of reliable variance across the first 12 components (Fig. 2I).

In the PC1–PC2 plane, population activity traced a roughly circular trajectory as stimulation phase advanced through the respiratory cycle (mean circularity across six mice, 0.62 [0.54, 0.74], Fig. 2J). Trajectories for different spots overlapped in this plane but separated along subsequent components. In three dimensions, this representation approximated a cylinder (Fig. 2K). Each point on the cylinder represented a pattern of firing rates across the same population of neurons. Changing *when* an input arrived moved the population response around the circumference of the cylinder, whereas changing *which* glomeruli were activated displaced it along its length. In the full population representation, glomerular identity extended across multiple dimensions orthogonal to the phase plane. Thus, the pattern of firing rates across PCx neurons separately represented both the identity and timing of glomerular input.

### Cortical output distributes preferred phases across the respiratory cycle

PCx neurons receive direct excitatory input from OB M/T cells and are extensively interconnected through recurrent cortical circuits. To reveal the specific contributions of feedforward and intracortical processing to the cortical representation of input phase, we expressed tetanus toxin light chain (TeLC) in PCx principal cells (Fig. 3A). This manipulation blocks synaptic output in infected neurons, and thereby eliminates recurrent excitation, the recruitment of feedback inhibition, and cortical feedback to the OB while preserving afferent excitation and feedforward inhibition in PCx (*24*). As reported previously, TeLC-PCx neurons were substantially more responsive to glomerular stimulation than controls (figs. S5 and S7).

**Figure 3.**
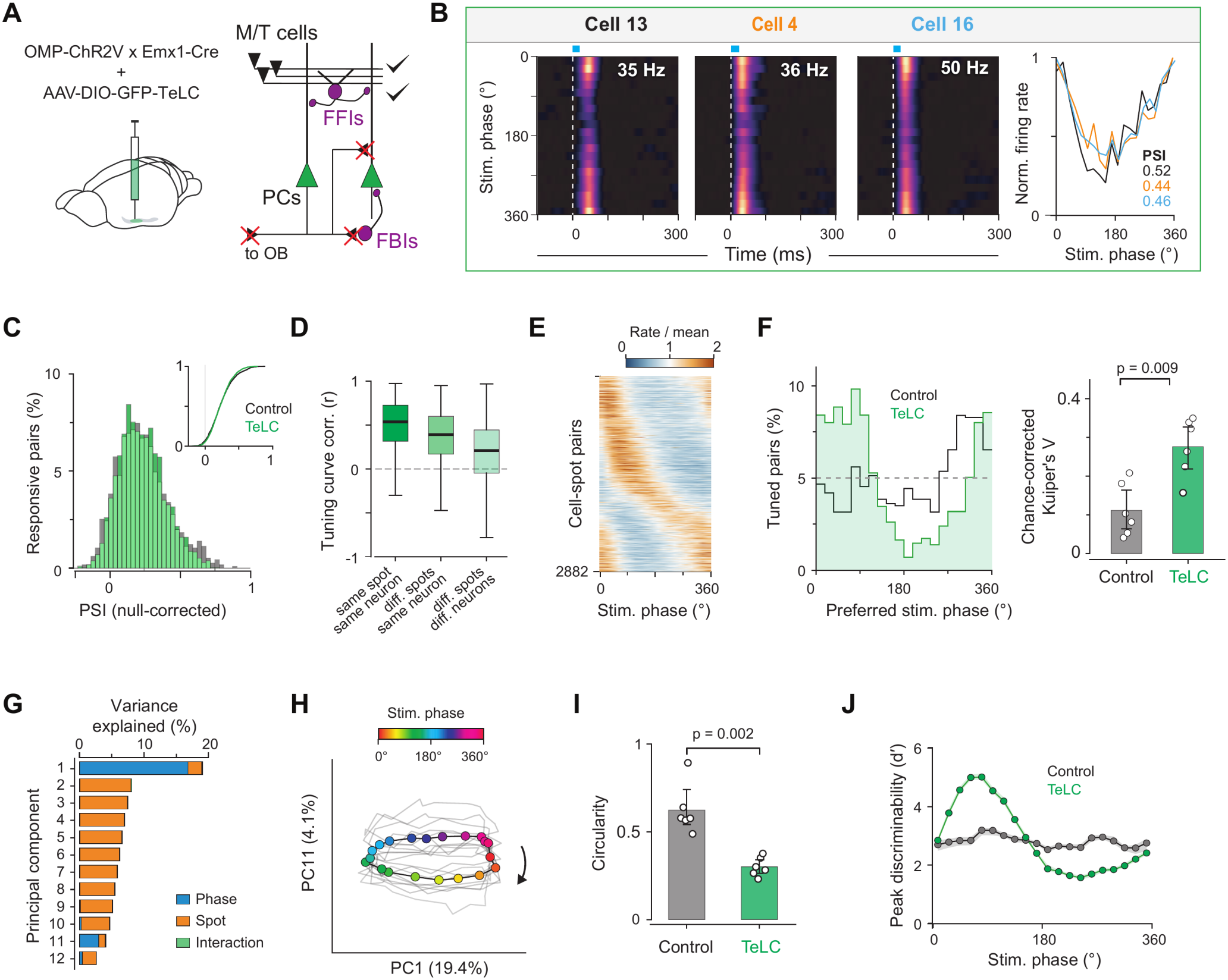
Cortical output distributes preferred phases across the respiratory cycle. (**A**) Left, TeLC expression in PCx excitatory neurons of OMP-ChR2V × Emx1-Cre mice injected with AAV-DIO-GFP-TeLC. Right, circuit schematic. TeLC blocks transmitter release from PCx principal cells (PCs), eliminating recurrent excitation and recruitment of feedback inhibitory neurons (FBIs) while preserving M/T-cell input (MTCs) and feedforward inhibition (FFIs). (**B**) Responses of three simultaneously recorded TeLC-PCx neurons to the same spot, shown as in Fig. 1D(ii) and 1D(iii); values give peak firing rate, and the tuning curves carry null-corrected PSIs. (**C**) Overlaid distributions of PSIs for responsive cell–spot pairs in TeLC-PCx (green; n = 2,882 pairs, 13 recordings, 6 mice) and control PCx (gray; n = 1,151 pairs). Inset, cumulative distributions. Median PSI: control, 0.220 [0.190, 0.265]; TeLC-PCx, 0.221 [0.180, 0.266]; p = 0.98, two-stage bootstrap. (**D**) Correlation between phase-tuning curves computed from independent halves of the trials in TeLC-PCx, as in Fig. 2E (508 neurons responsive to at least two spots, 13 recordings). Means: same spot, 0.498 [0.449, 0.546]; across spots, 0.378 [0.320, 0.438]; across neurons, 0.192. Across-spot correlation reached 76% [68, 81%] of the ceiling and exceeded the across-neuron control (p ≤ 0.001, permutation of neuron identity within experiment, 1,000 permutations). The across-neuron correlation is higher than in control PCx (0.023; Fig. 2E) because preferred phases cluster in TeLC-PCx (F). (**E**) Normalized phase-tuning curves of all 2,882 responsive TeLC-PCx cell–spot pairs, measured and ordered as in Fig. 1H. (**F**) Left, distribution of preferred stimulation phases for phase-tuned cell–spot pairs in TeLC-PCx (green; n = 2,260) and control PCx (black line; n = 858); dashed line, uniform distribution. Right, departure of each mouse’s preferred phases from uniformity (Kuiper’s V minus the value expected for uniformly distributed phases at that mouse’s number of tuned pairs). Points, individual mice; bars, mean with 95% CI (bootstrap over mice). Control, 0.111 [0.064, 0.164]; TeLC-PCx, 0.276 [0.218, 0.328]; p = 0.009, exact two-sided Mann–Whitney test. (**G**) Reliable (cross-validated) variance in each of the first 12 principal components of TeLC-PCx population activity, partitioned as in Fig. 2I. Medians over 1,000 draws of 397 neurons. Across the full population, phase accounted for 33.4% of reliable variance in control PCx and 24.8% in TeLC-PCx. (**H**) Population trajectory through stimulation phase in the plane of PC1 and PC11, the two components carrying the most phase variance in TeLC-PCx, from held-out responses. Plotted as in Fig. 2J. (**I**) Circularity of the phase trajectory, √(λ2/λ1), in control PCx (PC1–PC2) and TeLC-PCx (PC1–PC11). Points, individual mice; bars, mean with 95% CI (bootstrap over mice). Control, 0.62 [0.54, 0.74]; TeLC-PCx, 0.30 [0.26, 0.34]; p = 0.002, exact permutation of condition labels across mice (6 and 6 mice; the smallest attainable p). (**J**) Peak discriminability (d′) of a model readout unit restricted to excitatory (non-negative) weights, at each input phase, for control PCx (gray) and TeLC-PCx (green). Line, median over draws; shading, 95% CI (200 neurons per draw, 100 draws).

Phase selectivity was nearly identical in control and TeLC-PCx (median PSI: control, 0.220 [0.190, 0.265]; TeLC-PCx, 0.221 [0.180, 0.266]; p = 0.98, two-stage bootstrap on the difference of medians; Fig. 3C). Phase tuning was also conserved across inputs, with across-spot correlations reaching 76% [68, 81%] of the upper bound, compared with 78% in controls (Fig. 3D). However, preferred stimulation phases clustered tightly around inhalation (mean chance-corrected Kuiper’s V across mice: control, 0.111 [0.064, 0.164]; TeLC-PCx, 0.276 [0.218, 0.328]; n = 6 mice per group, p = 0.009, exact two-sided Mann–Whitney; Fig. 3E,F). This clustering was even more pronounced than in the OB (compare Fig. 1H). Thus, feedforward circuitry was sufficient to support strong, input-invariant phase tuning, whereas PCx neurons themselves redistributed phase preferences across the respiratory cycle.

This redistribution was reflected in the geometry of population activity. In control PCx, stimulation phase accounted for most of the variance in the first two principal components (Fig. 2I). In TeLC-PCx, phase-related variance was concentrated in PC1, with the next largest contribution appearing in PC11 (Fig. 3G). The trajectory of population activity through the respiratory cycle flattened to become more elliptical (circularity, 0.62 [0.54, 0.74] in control PCx and 0.30 [0.26, 0.34] in TeLC-PCx, *p* = 0.002, Fig. 3H,I).

To assess the consequences of this redistribution for downstream circuits, we modeled a neuron pooling excitatory inputs from PCx and measured its ability to discriminate stimulation phases (Methods). With input from control PCx, peak discriminability varied little across the respiratory cycle (d′, 2.5–3.2). With input from TeLC-PCx, it exceeded 4 at 45–117° but fell below 2 at 189–315° (Fig. 3J). Thus, redistributing phase preferences improved discrimination later in the cycle at the expense of peak discriminability early in the cycle.

### The timing of spontaneous firing predicts when cortical neurons are most responsive

A PCx neuron’s preferred stimulation phase was largely a property of the neuron itself. This could arise if individual neurons were preferentially excitable at different phases of respiration. We therefore recorded spontaneous firing in the same neurons upon completion of spot stimulation.

Individual neurons fired preferentially at different phases of respiration (Fig. 4A). Spontaneous firing was significantly phase locked to respiration in 66% of neurons (341/519). Given the low spontaneous firing rates (median 2.5 Hz, interquartile range 1.3–5.4 Hz) and relatively short recordings (10–31 min, median 18.6 min), this fraction likely underestimates the prevalence of phase locking. Individual phase preferences were stable throughout the recording (fig. S6) and spanned the respiratory cycle across the population (Fig. 4B). As respiration progressed, spontaneous population activity traced a roughly circular trajectory in the plane of the first two principal components (Fig. 4C).

**Figure 4.**
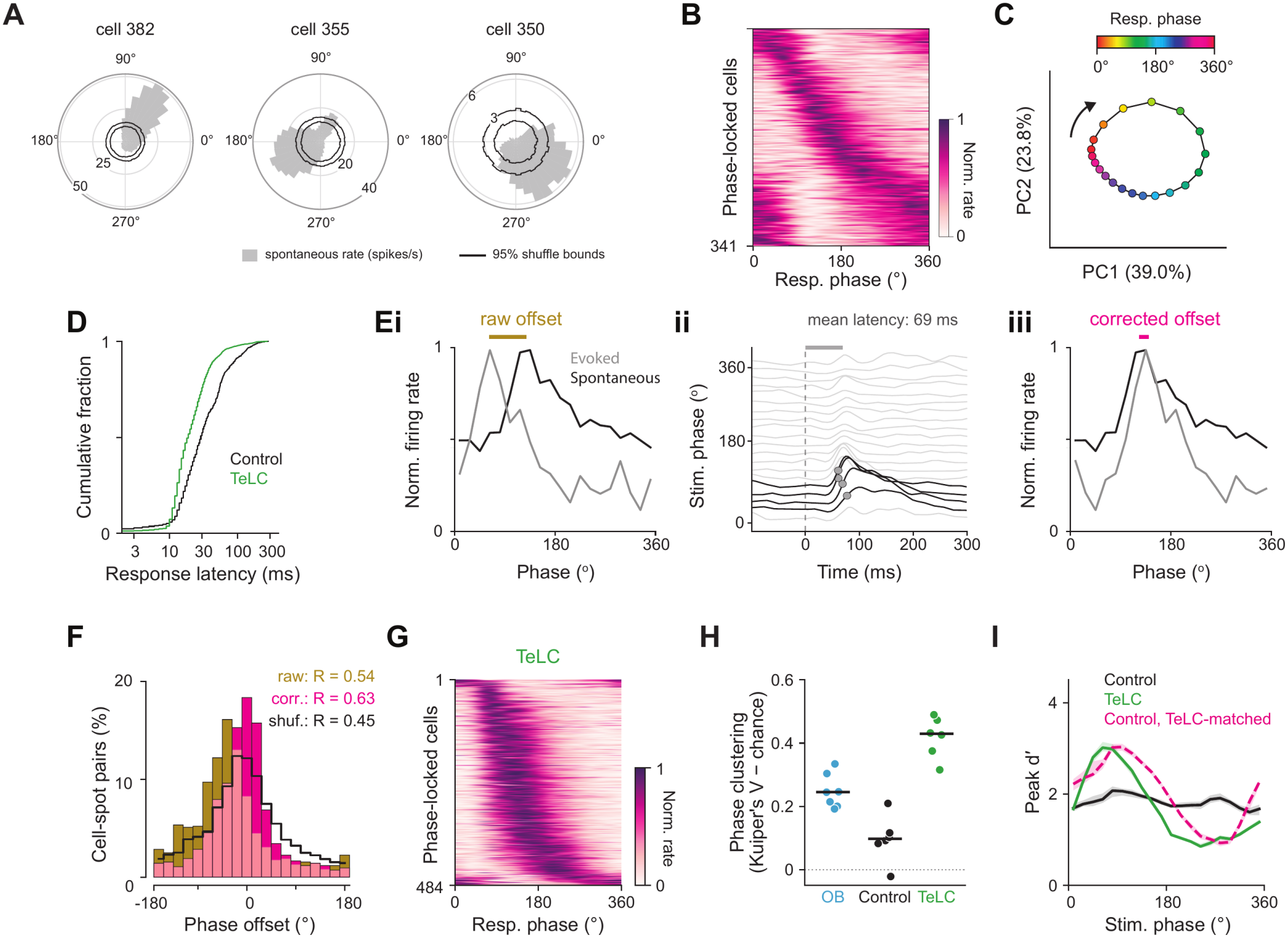
The timing of spontaneous firing predicts when cortical neurons are most responsive. (**A**) Polar histograms of spike phase during spontaneous activity for three simultaneously recorded control PCx neurons (gray; radial axis, spikes/s). Black lines, 95% interval of a null in which respiratory cycles were shuffled. Inhalation onset at 0°. (**B**) Normalized spontaneous firing rate across the respiratory cycle for the 341 phase-locked control PCx neurons, ordered by preferred phase. Rows were ordered using odd cycles and display even cycles. (**C**) Spontaneous population activity of all 519 control PCx neurons, averaged within each of 20 respiratory-phase bins (colors) and projected onto the first two principal components. Axis labels, variance explained. Arrow, direction of phase. (**D**) Cumulative distributions of response latency for responsive cell–spot pairs in control PCx and TeLC-PCx. Median latency: control PCx, 29 ms [25, 32]; TeLC-PCx, 19 ms [16, 23]; p = 0.006, experiment-level permutation. (**E**) Alignment of spontaneous and evoked phase preference for one cell–spot pair. (i) Spontaneous phase locking (black) and stimulation-phase tuning (gray) before correction for response latency; gold bar, raw offset. (ii) Peristimulus time histograms for each stimulation-phase bin; significantly responsive bins in black; circles, latency to half-maximum. Mean latency, 69 ms. (iii) As in (i), after shifting the stimulation-phase tuning curve by the mean response latency; magenta bar, corrected offset. (**F**) Distribution of offsets between evoked and spontaneous preferred phase for 845 cell–spot pairs from phase-locked control PCx neurons: before latency correction (gold, raw), after correction by each pair’s own latency (magenta, corr.), and after correction by latencies permuted among pairs within each experiment (black line, shuf.). Evoked tuning was measured in a 60 ms window centered on each pair’s response latency (Methods). Mean offsets: raw, −45° [−58°, −37°]; latency-corrected, −9° [−17°, −2°]; latency-permuted, −8°. Mean resultant length, R: raw, 0.54; latency-corrected, 0.63; latency-permuted, 0.45. Own versus permuted latencies, p < 0.001, permutation test. (**G**) Normalized spontaneous firing rate across the respiratory cycle for the 484 phase-locked TeLC-PCx neurons, plotted as in B. (**H**) Departure of each mouse’s spontaneous preferred phases from uniformity (Kuiper’s V minus chance, as in Fig. 3F), for the OB, control PCx and TeLC-PCx. Dots, individual mice; horizontal lines, medians. OB, 0.245 (7 mice, 199 phase-locked cells); control PCx, 0.097 (6 mice, 341 cells); TeLC-PCx, 0.429 (6 mice, 484 cells). Control versus TeLC-PCx, p = 0.002, exact two-sided Mann–Whitney test. (**I**) Peak discriminability (d′) of a model readout unit restricted to excitatory weights, at each input phase, for control PCx, TeLC-PCx, and a subset of control neurons whose distribution of spontaneous preferred phases was matched to that of TeLC-PCx. Lines, medians over 200 draws of 60 phase-locked neurons.

If spontaneous firing reflects rhythmic fluctuations in excitability, an input should be most effective when the resulting spikes fall near the neuron’s preferred phase of spontaneous firing. The preferred stimulation phase should therefore precede the preferred phase of spontaneous firing by an interval corresponding to the neuron’s response latency. Because response latencies varied widely across cell–spot pairs (Fig. 4D), we shifted each stimulation-phase tuning curve forward by its measured response latency (Fig. 4E).

Across 845 cell–spot pairs from phase-locked PCx neurons, the preferred stimulation phase preceded the preferred phase of spontaneous firing (mean offset, −45° [−58°, −37°]). Correcting for response latency reduced the mean offset to −9° [−17°, −2°] and narrowed the distribution of offsets (mean resultant length, *R*, increased from 0.54 to 0.63, Fig. 4F). Response latencies were cell-spot specific, as randomly reassigning latencies among cell–spot pairs within the same recording also reduced the mean offset (−8°) but broadened the distribution (*R* = 0.45, *p* < 0.001). Thus, in intact PCx, a neuron’s preferred phase of spontaneous firing and its response latency together predicted when a glomerular input would be most effective.

Blocking cortical output also altered the temporal organization of spontaneous activity. Preferred phases of spontaneous firing were more tightly clustered in TeLC-PCx than in control PCx (median chance-corrected Kuiper’s *V* across mice, 0.429 and 0.097, respectively, *p* = 0.002, Fig. 4G,H, compare Fig. 4B). To determine how this clustering affected phase discrimination, we subsampled control neurons to match the distribution of preferred spontaneous firing phases in TeLC-PCx and repeated the excitatory readout analysis of Fig. 3J using their evoked responses (Methods). Discriminability became similarly uneven across the respiratory cycle (Fig. 4I), although the broader profile in the matched population may reflect the longer and more variable response latencies in intact PCx (Fig. 4D). Thus, selecting neurons by their spontaneous firing phases alone largely reproduced the effect of blocking cortical output on the discrimination of input timing.

### Phase tuning in PCx requires sensory input driven by nasal airflow

Although individual PCx neurons fired spontaneously at different phases of respiration, they were entrained to a common rhythm. This entrainment could arise from a central signal originating in the brainstem circuits that generate respiration or from sensory reafference driven by nasal airflow. To test whether sensory reafference was necessary, we recorded from the same PCx neurons during contralateral and then ipsilateral naris occlusion (six mice, Fig. 5A). Both conditions preserved the central respiratory rhythm, but only ipsilateral occlusion interrupted airflow on the recorded side.

**Figure 5.**
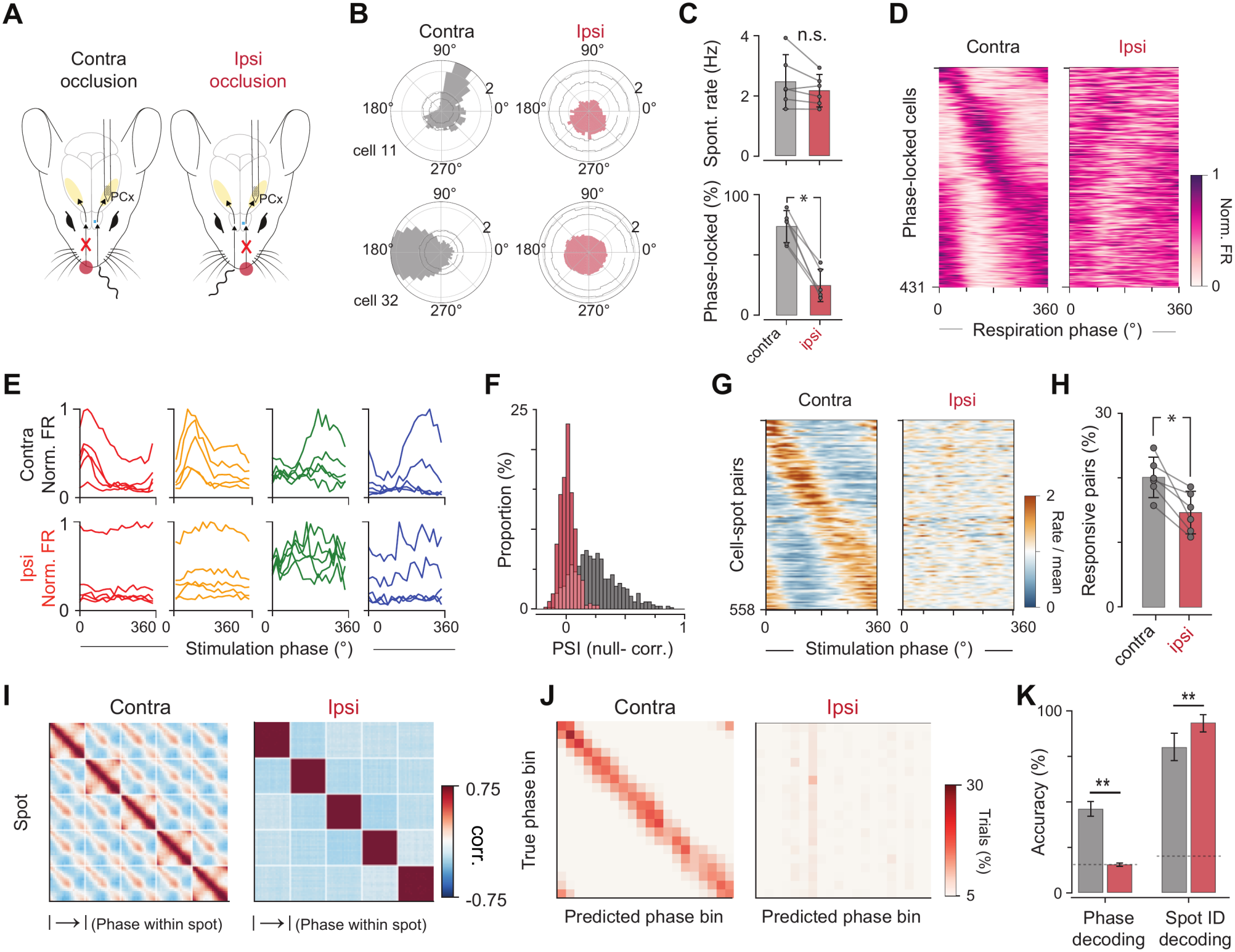
Phase tuning in PCx requires nasal reafference. (**A**) Experimental schematic. The same PCx neurons were recorded with the contralateral naris occluded and then with the ipsilateral naris occluded (573 neurons, 6 mice). (**B**) Polar histograms of spontaneous spike phase for two simultaneously recorded neurons under each condition (contra, gray; ipsi, red; radial axis, spikes/s). Black lines, 95% interval of the cycle-shuffle null. (**C**) Top, spontaneous firing rate: contralateral, 2.5 Hz [1.6, 3.4]; ipsilateral, 2.2 Hz [1.6, 2.7]; p = 0.094. Bottom, percentage of neurons phase locked during spontaneous activity: contralateral, 73.6% [60.3, 86.9%]; ipsilateral, 24.7% [11.4, 38.0%]; p = 0.031. Points, individual mice, connected across conditions; bars, mean with 95% CI (t). Two-sided Wilcoxon signed-rank tests, 6 mice; 0.031 is the smallest attainable p. (**D**) Normalized spontaneous firing rate across the respiratory cycle for the neurons phase locked under contralateral occlusion, under each condition, ordered by preferred phase under contralateral occlusion. Rows were ordered using odd cycles and display even cycles under contralateral occlusion and all cycles under ipsilateral occlusion. (**E**) Phase-tuning curves for all five spots of four example neurons (columns) under contralateral (top) and ipsilateral (bottom) occlusion. (**F**) Distributions of null-corrected PSIs for responsive cell–spot pairs under contralateral (gray; n = 558 pairs, 275 neurons) and ipsilateral (red; n = 418 pairs, 232 neurons) occlusion. Median PSI: contralateral, 0.224 [0.190, 0.268]; ipsilateral, 0.008 [0.002, 0.016] (two-stage bootstrap); p = 0.031, two-sided Wilcoxon signed-rank test on per-mouse medians, 6 mice. Phase tuned: contralateral, 74.7% of responsive pairs (417/558); ipsilateral, 7.7% (32/418). (**G**) Normalized phase-tuning curves of the 558 cell–spot pairs responsive under contralateral occlusion, under each condition. Rows were ordered by preferred phase under contralateral occlusion using odd trials; even trials are shown for both conditions. (**H**) Percentage of cell–spot pairs responsive to stimulation: contralateral, 20.1% [16.9, 23.3%]; ipsilateral, 14.7% [11.4, 18.0%]; p = 0.031, two-sided Wilcoxon signed-rank test, 6 mice. Points, individual mice; bars, mean with 95% CI (t). (**I**) Correlation between population response vectors for all spot × phase combinations under each condition. Blocks are spots; within each block, phase advances from 0° to 360°. (**J**) Confusion matrices for decoding stimulation phase under each condition: percentage of held-out trials from each true phase bin assigned to each predicted bin. The color scale starts at 5%, chance for a single bin. (**K**) Accuracy of phase decoding (within ±1 bin; chance, 15%) and of phase-agnostic spot-identity decoding (chance, 20%). Phase: contralateral, 45.8% [41.9, 50.0%]; ipsilateral, 15.3% [14.3, 16.2%]; decoders trained on shuffled labels, 15.0% in both conditions. Spot identity: contralateral, 79.8% [72.6, 87.7%]; ipsilateral, 93.3% [88.3, 97.8%]; both p ≤ 0.01, two-sided tests on paired draws. Decoders drew 200 of all 573 neurons per draw, the same neurons in both conditions (200 draws). Bars, mean; error bars, 95% interval over draws; dashed lines, chance.

Ipsilateral occlusion reduced the fraction of PCx neurons phase locked to respiration from 73.6% to 24.7% (*p* = 0.031), with little change in mean spontaneous firing rate (2.5 versus 2.2 Hz, *p* = 0.094; Fig. 5B–D).

PCx neurons remained responsive to glomerular stimulation, but phase tuning was nearly abolished, with median PSI falling from 0.224 to 0.008 (*p* = 0.031; Fig. 5E– G). The fraction of responsive cell–spot pairs decreased more modestly, from 20.1% to 14.7% (*p* = 0.031; Fig. 5H), consistent with airflow-driven activity facilitating responses at preferred phases.

The loss of phase tuning selectively disrupted one dimension of the cortical representation (Fig. 2K). After ipsilateral occlusion, stimulation of the same spot evoked similar patterns of cortical activity throughout the respiratory cycle, whereas stimulation of different spots elicited distinct patterns even at the same phase (Fig. 5I). We trained linear classifiers to decode stimulation phase and spot identity from spike counts in the 300 ms following stimulation (Methods). Ipsilateral occlusion reduced phase decoding accuracy from 45.8% to chance (15.3%, chance 15%, allowing an error of one phase bin in either direction). In contrast, decoding accuracy for spot identity increased from 79.8% to 93.3% (Fig. 5J,K). Without ipsilateral airflow, cortical firing rates more reliably distinguished *which* glomeruli were activated but carried little information about *when* they were activated.

### Odors elicit odor-specific firing rates at neuron-specific respiratory phases

Individual M/T cells respond to different odors at different latencies and respiratory phases (*11—15*). If PCx neurons simply followed the timing of their inputs, their response phases should therefore vary with odor identity. Our optogenetic experiments suggested a different prediction. If the temporal preferences of individual PCx neurons gate their responses to odors, response phases should span the respiratory cycle across neurons yet remain relatively consistent across odors within each neuron.

We reanalyzed recordings from 840 PCx neurons in 16 experiments in which ten monomolecular odorants were presented for one second, spanning several respiratory cycles (*25*) (Fig. 6A). Despite the prolonged stimulus, individual neurons responded in brief bursts at characteristic phases of respiration (Fig. 6B). During the first sniff, responses peaked at different phases in different neurons. Within each neuron, however, responses to different odors tended to peak at similar phases despite marked differences in amplitude (Fig. 6C).

**Figure 6.**
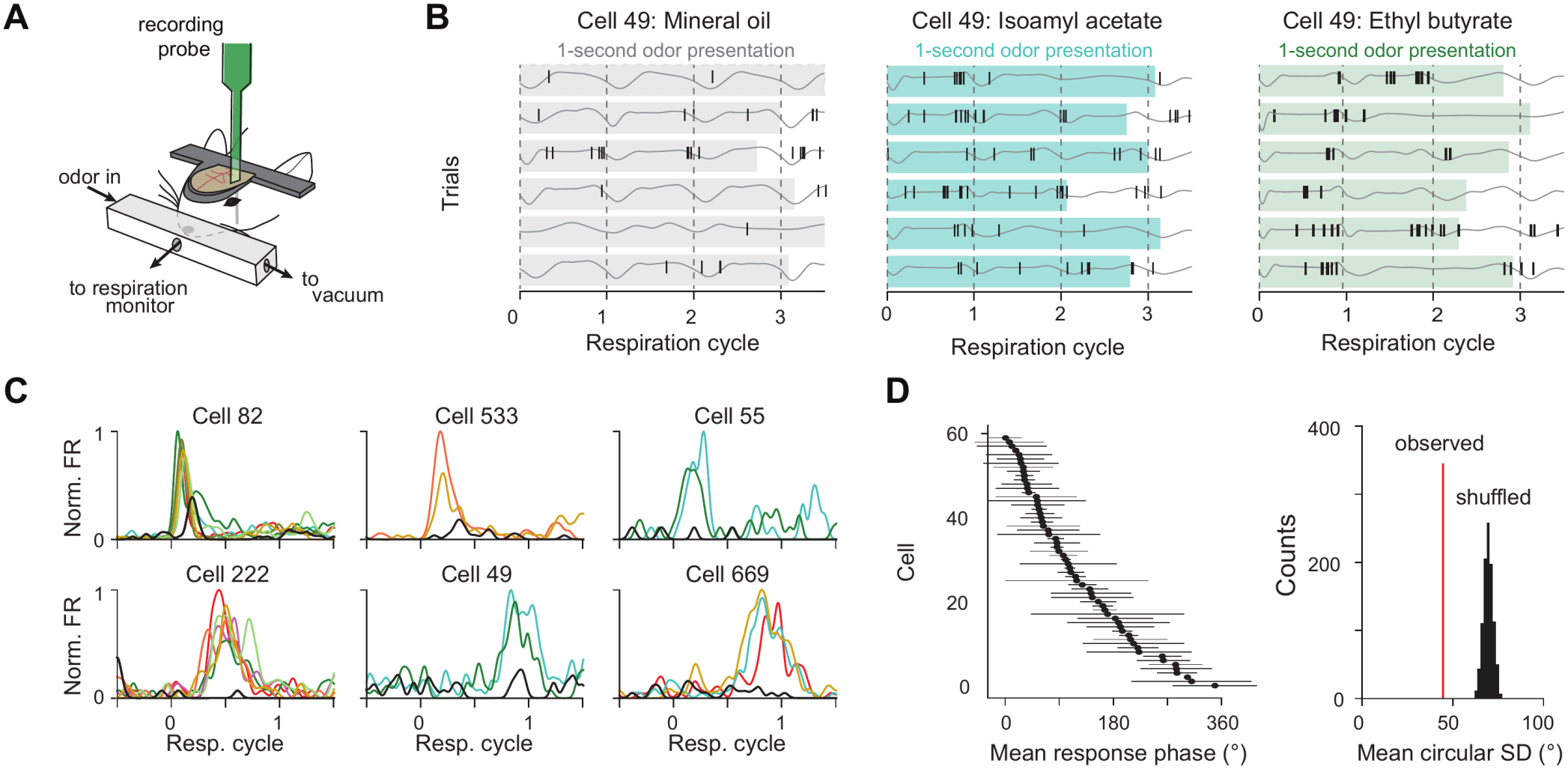
Odors elicit odor-specific firing rates at neuron-specific respiratory phases. (**A**) Recording configuration for odor stimulation [data from (*25*)]. (**B**) Respiration (gray traces) and spikes (ticks) of one PCx neuron (cell 49) on single trials of mineral oil, isoamyl acetate and ethyl butyrate, aligned to inhalation onset and plotted in respiratory cycles. Shading, 1 s odor presentation; dashed lines, inhalation onsets. (**C**) Normalized firing rate as a function of respiratory cycle after odor onset for six neurons responding significantly to multiple odorants. Colors, odors; black, mineral oil. (**D**) Left, circular mean (circles) and standard deviation (horizontal lines) of preferred response phase across odors for the 60 neurons responding to at least three odors, ordered by mean phase (dataset: 840 neurons, 16 recordings). Right, observed mean within-neuron standard deviation of response phase (red) and its distribution after shuffling response phases across neurons (black; p ≤ 0.001, 1,000 shuffles).

For the 60 neurons that responded to at least three odors, we measured the mean spike phase of each odor response during the first sniff. Across neurons, response phases spanned the respiratory cycle (Fig. 6D, left). Within individual neurons, response phases varied less across odors than expected after shuffling phases across neurons (mean circular SD, 44.6° [37.2°, 52.1°] versus 69.5°, *p* ≤ 0.001, permutation test, Fig. 6D, right). How strongly a PCx neuron responded depended on the odor. Its preferred phase of firing was largely a property of the neuron itself.

## DISCUSSION

A general principle of sensory coding is that stimulus features are represented across populations of differently tuned neurons. In primary visual cortex, individual neurons prefer contours of specific orientations, and their preferences collectively span all orientations. In piriform cortex, individual neurons respond preferentially to inputs arriving at specific phases of respiration, and their preferences collectively span the respiratory cycle. Thus, a cortical population whose odor preferences exhibit little apparent systematicity is systematically organized in time.

This temporal organization is evident in the absence of odors. Individual PCx neurons fired spontaneously at characteristic phases of respiration that, together with their response latencies, predicted when sensory input was most effective. We propose that rhythmic fluctuations in excitability, inferred from spontaneous spiking, act as a temporal filter on incoming sensory signals. Whether these fluctuations reflect changes in membrane potential, synaptic conductance, or both remains to be determined. Because this filter differs across neurons, an identical input can recruit different subsets of its postsynaptic targets depending on when it arrives (*26*).

### Circuit mechanisms underlying temporal organization

Optogenetic stimulation allowed us to activate the same glomerular inputs while independently eliminating nasal airflow. Ipsilateral naris occlusion markedly reduced both spontaneous phase locking and evoked phase tuning while largely preserving spontaneous firing rates. Thus, although the respiratory rhythm is generated centrally, its influence on cortical responsiveness depends on sensory reafference, likely through mechanosensitive olfactory sensory neurons (*10, 27, 28*).

A similar relationship between ongoing and sensory-evoked activity has been observed in rodent somatosensory cortex. There, a neuron’s preferred firing phase during free whisking predicts the phase of the whisking cycle at which it responds most strongly to touch (*29*). Curtis and Kleinfeld proposed that whisking-related reafference recruits shunting inhibition that gates touch responses. In both whisking and sniffing, the act of sampling may therefore establish the temporal filter through which sensory inputs are processed.

How does a common respiratory drive give rise to such diverse temporal preferences? A common sensory drive from nasal airflow might be expected to make cortical neurons most responsive at similar phases. Indeed, blocking cortical output preserved strong phase selectivity but concentrated preferred phases near inhalation. Feedforward circuitry is therefore sufficient to establish phase selectivity, while cortical output distributes preferences across the respiratory cycle. Modeled downstream neurons pooling excitatory inputs from intact PCx could distinguish inputs arriving throughout the cycle, whereas those receiving input from TeLC-PCx did so most effectively near inhalation.

Recurrent excitation in PCx recruits powerful feedback inhibition (*24*) and is required for the generation of respiration-coupled gamma oscillations (*30*). How the temporal organization of PCx is reflected in its connectivity remains unknown. Neurons with similar phase preferences might be preferentially interconnected, while excitation and inhibition between neurons with systematically offset preferences could help distribute responsiveness across the respiratory cycle. Cortical feedback to the OB modulates M/T-cell responses (*31–33*) and could also contribute to the diversity of cortical phase preferences by desynchronizing M/T-cell activity. Blocking cortical output did not detectably alter respiratory entrainment of individual OB neurons (*24*), but we did not measure OB responses to glomerular stimulation in these mice.

### Spike timing and cortical ensemble membership

Individual M/T cells respond to different odors at different latencies and respiratory phases, and incorporating spike timing substantially improves the decoding of odor identity in the OB (*11, 15*). In PCx, however, spike timing provides little improvement over spike counts alone (*34, 35*). Our findings offer an explanation. Respiratory phase locking constrains when individual PCx neurons fire, even as different odors drive them at markedly different rates. The timing of cortical spikes thus largely reflects each neuron’s temporal preference rather than odor identity. A related prediction of odor-independent response timing was made in a model of persistent activity in olfactory circuits (*36*).

Individual neurons maintained stable respiratory phase preferences throughout our recordings. Whether these preferences persist across days and behavioral states, or can be modified by experience, remains unknown. Because neurons with similar phase preferences are more likely to fire together, respiratory phase locking may influence the composition of cortical cell assemblies (*37*). A neuron could change its membership in cortical assemblies simply by shifting its preferred phase of firing, even if its odor tuning remained unchanged.

### Exploiting the temporal structure of sensory input

A gas chromatograph separates the components of a mixture in time. Molecules introduced into the column simultaneously emerge at different times according to their physicochemical properties. In 1973, Mozell and Jagodowicz (*38*) replaced the column of a gas chromatograph with the olfactory sac of a living frog and demonstrated that the nose itself could perform such a separation. Odors evoke a temporally dispersed sequence of glomerular activation within a sniff (8–10). Odorant transport and metabolism, receptor sensitivity and the dynamics of OB circuitry all contribute to the temporal dispersion of sensory input to cortex (14, 39, 40). Exploiting this dispersion requires more than simply integrating successive inputs. Inhalation establishes a common temporal reference, and the distribution of phase preferences across PCx neurons provides a mechanism for timestamping individual inputs.

The earliest glomerular inputs can support rapid odor identification (*16, 41, 42*), whereas more difficult discriminations may require later-arriving information (*43–45*). In the zebrafish OB, initially similar representations of related odors become progressively more distinct (*46*). Early activity may thus emphasize what odors have in common and later activity what distinguishes them. By preserving both representations in distinct cortical ensembles, PCx could allow downstream circuits to favor generalization or discrimination by selectively weighting inputs from neurons with different temporal preferences.

### From spatiotemporal input to a population rate code

Individual neurons can multiplex information by independently varying their firing rates and the timing of their spikes relative to an ongoing rhythm (*3, 5*). Transforming a phase code into a rate code poses a problem when firing rates already convey other information. In the PCx, a change in a neuron’s firing rate could reflect a change in either the identity or the timing of its glomerular input.

This ambiguity is resolved across the population. Neurons responsive to the same glomerular input differ in their temporal preferences, while neurons with similar temporal preferences differ in which inputs drive them most strongly. The conservation of individual neurons’ phase preferences across inputs provides a common set of temporal basis functions that different glomerular inputs engage to different degrees. The resulting separation of input identity and timing is evident in the cylindrical geometry of population activity (Fig. 2K).

This geometry has a simple consequence for downstream circuits. A neuron pooling inputs from PCx neurons with similar temporal preferences but diverse glomerular tuning could register when an input arrived regardless of its identity. A neuron pooling inputs from PCx neurons with similar glomerular tuning but diverse temporal preferences could register its identity regardless of when it arrived. The same cortical neuron could contribute to both computations.

Although respiration is essential for establishing this representation, a downstream circuit could recover both the identity and timing of sensory inputs without tracking respiration or resolving the timing of individual cortical spikes. The information is temporal, but the code is not.

## ACKNOWLEDGMENTS

We thank Larry Abbott, Richard Axel, Lindsey Glickfeld, Kenneth Harris, and John Pearson for helpful conversations, and Alexander Fleischmann, Lindsey Glickfeld, Michael Long, Troy Margrie, Richard Mooney, and Massimo Scanziani for feedback on the manuscript. This work was supported by National Institutes of Health grant U19NS112953 (DR, KMF); National Institutes of Health grant R01DC022619 (KMF); National Institutes of Health grant F31DC020737 (RMB).

## AUTHOR CONTRIBUTIONS

Conceptualization: RMB, KMF Investigation: RMB

Data curation: RMB, ENW

Formal analysis: RMB, ENW, KMF

Funding acquisition: KMF

Methodology: RMB, EC, DR, KMF

Software: RMB, KMF

Project administration: KMF

Supervision: KMF

Visualization: RMB, KMF

Writing – original draft: RMB, KMF Writing – review and editing: All authors

## MATERIALS AND METHODS

### Subjects

All procedures were approved by Duke University’s animal care and use committee and were performed in compliance with the NIH guidelines for the care and use of laboratory animals. Patterned optogenetic electrophysiology experiments were conducted in OMP-ChR2-Venus (*47*) heterozygous mice originally obtained from the Rinberg lab and maintained in the Franks lab. Heterozygous OMP-ChR2-Venus x Emx1-Cre (JAX 005628) crosses were used in tetanus toxin experiments. All experimental subjects were adults (≥P60) and approximately equal numbers of male and female mice were used.

### Olfactory bulb cranial window implantation

Mice were anesthetized with ketamine (50 mg/kg, i.p.), xylazine (2 mg/kg, i.p.) and isoflurane (4% in 100% O_2_, 1 L/min) and given buprenorphine-SR (0.05 mg/kg s.c.) at the onset of surgery. After initial induction, isoflurane was maintained at 1-2% throughout the duration of surgery. A 3 mm-diameter circular craniotomy was performed over the olfactory bulb using a dental drill. The skull was removed and replaced with a circular 3 mm glass coverslip (Warner Instruments), which was secured in place using a mix of self-curing acrylic resin powder (Orthojet, Lang Dental) and cyanoacrylate glue (Loctite super glue). After window implantation, the surface of the window was leveled so that stimulation could be performed in the same plane across the bulb. The angle of the head was then measured, and this angle was used to calculate corrected starting coordinates for acute probe implantation. For recordings made in the olfactory bulb, the cranial window was pre-drilled with a ¼ mm hole, and during surgery this hole was positioned over the medial edge of the left hemisphere of the bulb. Immediately after implantation, the hole was covered using a quick-drying biocompatible silicone elastomer (Kwik-Cast, World Precision Instruments). After window implantation, a custom titanium headpost was lowered into place with a stereotaxic arm and affixed to the skull with Metabond (Parkell, Inc.). Post-surgery, animals were allowed to recover for 1-2 weeks prior to experiments.

### Intracranial viral injections

To express tetanus toxin in principal cells within PCx, homozygous OMP-ChR2-Venus mice were crossed with homozygous Emx1-Cre breeders (Jackson labs, #005628), yielding heterozygous OMP-ChR2-Venus x Emx1-Cre crosses. These mice were injected with an AAV encoding tetanus toxin (AAV8-hSyn-FLEX-TeLC-P2A-dTomato or AAV8-hSyn-DIO-GFP-TeLC) at four sites along the anterior-posterior axis of piriform of the left hemisphere where recordings were made (all coordinates reported in mm as [AP, ML, DV]). Site 1 [2.21, 1.75, 3.75], site 2 [1.75, 2.5, 3.75], site 3 [1.25, 3, 4], site 4 [0.72, 3.25, 4.1] (200-400 nL/site, 50 nL/min). One week after the virus injection, mice were head-posted and implanted with a cranial window over the olfactory bulb. Electrophysiology experiments were performed one week after surgery, allowing a total of two weeks for viral expression. Viral expression throughout the PCx was confirmed by post-hoc immunostaining and histological analysis. Experiments from two mice were excluded due to absent or extremely sparse viral expression.

### Immunohistochemistry

Mice were anesthetized using isoflurane and then perfused transcardially with cold 4% paraformaldehyde in 0.2 M phosphate buffer (4% PFA). Brains were dissected and post-fixed for at least 24 hours in 4% PFA at 4°C. Brains were then sliced into 50 μm coronal sections using a vibrating microtome submerged in cold 1 x phosphate-buffered saline (PBS, Sigma, P4417). To assess TeLC expression, depending on which virus was used, slices were stained for either GFP or dTomato. Sections were permeabilized using 0.1% Triton X-100 (Acros Organics 327371000) in 1 x PBS (t-PBS) for three washes and then with 0.3% t-PBS for one wash. Slices were incubated with chicken anti-GFP (1:400, Invitrogen, A10262) or rabbit anti-RFP (1:400, Rockland, 600-401-379) in blocking buffer (5% normal goat serum; EMD Millipore, S26) in 0.3% t-PBS overnight at 4°C. The next day, slices were rinsed in 0.1% t-PBS for three washes and then incubated in AlexaFluor 488 goat anti-chicken (1:400, Life Technologies, A11039) or AlexaFluor 555 goat anti-rabbit (1:400, Invitrogen, A32732) and NeuroTrace 435/455 (1:300, Life Technologies, N21479) in blocking buffer overnight at 4°C. Slices were again washed in 0.1% t-PBS and then mounted and coverslipped with Fluoromount-G. Fluorescence images were taken using a Keyence BZX-800 fluorescence microscope.

### Electrophysiology

Recordings in piriform were performed 1-2 weeks after window implantation. Mice were habituated to the recording rig in ~30-minute-long sessions for 2-3 days prior to recordings. On the day of the recording, mice were briefly anesthetized (1-2% isoflurane), and a small craniotomy was performed just lateral to the midline on the hemisphere contralateral to the recording site. An acute probe (NeuroNexus A2x32-poly5-10mm-205-200-100) was then lowered at a 45° angle into piriform cortex contralateral from the craniotomy site using a Patchstar Micromanipulator (Scientifica, UK). All recordings were made using a diagonal probe insertion from the contralateral (right) hemisphere, as the optical set-up precluded vertical probe insertions into the ipsilateral (left) side of the brain. The piriform cortex was identified by the targeted stereotaxic coordinates and the layer-specific LFP signals typical of this region. To ensure recording stability and recovery from anesthesia, the probe was allowed to settle in the brain for one hour before the start of experiments. To verify probe positioning, before each recording, the probe was painted with a membrane-permeable dye (DiI, DiO, or DiD, Life Technologies), and histology was examined post hoc to identify the probe track.

Electrophysiological signals were acquired through a NeuroNexus A64 adaptor, digitized at 30 kHz by an Intan RHD2132 headstage, and recorded using a multi-channel data acquisition system (Open Ephys). Experimental events and respiration were recorded at 30 kHz using an analog/digital I/O board (Open Ephys). Respiration was monitored using a microbridge mass airflow sensor (Honeywell AWM3300V) positioned over the animal’s nose using a custom 3D-printed nose port. In all experiments, negative airflow corresponds to inhalations resulting in negative deflections in the sensor output voltage.

For recordings made in the olfactory bulb, the Kwik-Cast was removed from the small hole in the window, and this opening was covered with sterile artificial CSF (aCSF). A small opening was made in the exposed dura, and the probe was inserted ~565 μm in the lateral direction at a 45° angle into the dorsal mitral cell layer (~400 μm ventral to the OB surface) identified by a dense band of high-frequency activity typical of this layer. In each mouse, the hole in the window was located at a slightly different position along the anterior-posterior axis of the bulb. Thus, mitral/tufted cell activity was sampled from various locations throughout the dorsal bulb. Like in PCx recordings, all OB recordings were performed in the left hemisphere.

Spike sorting was performed as described previously (*48*). Briefly, to identify well-isolated units, spiking data was sorted using SpyKING CIRCUS (*49*). Isolated clusters were manually curated, and any unit with >1% of interspike intervals violating the 2 ms refractory period or units that appeared noisy with an unstructured autocorrelogram were removed. Pairs of units with similar waveforms and coordinated refractory periods in the cross-correlogram were combined into single clusters and included in the curated set of well-isolated units.

### Patterned photostimulation

Patterned photostimulation was achieved using a digital micromirror device system (Mightex Polygon 1000). In this system, light from a 463 nm fiber-coupled laser source is directed onto the micromirror array. The resulting light patterns are then passed through an 80/20 beam splitter (Mightex) into a 4x objective (Olympus) and then onto the surface of the olfactory bulb. A CCD camera (Retiga R6) was used to confirm the focus and proper positioning of the light spots. Patterns were generated using custom software written in Python, and the DMD was controlled using an external microcontroller (Arduino Uno). Stimuli were timestamped by recording an output TTL pulse from the DMD generated each time a new frame was presented. Unless stated otherwise, stimulation parameters were: spot size: 100 μm × 100 μm, power: 60 mW/mm^2^; dwell time: 20 ms. Every 300 ms, one of ten spots or a blank (no light) was presented in pseudorandom order. In a separate cohort of 3 mice, 60 μm × 60 μm spots, approximating the size of a single glomerulus, were used with the same 20 ms dwell time and power, 60 mW/mm^2^ (fig. S4).

### Estimation of stimulation phase

Respiration traces sampled at 30 kHz were smoothed with a first-order Butterworth filter with a cutoff frequency of 10 Hz. A Hilbert transform was then applied to this filtered trace to estimate the instantaneous phase of the respiration cycle. The recovered signal was phase-shifted such that 0° corresponded to the beginning of inhalation. Linear phase was then estimated by linearly interpolating between each identified inhalation (the Hilbert transform minima). To bin stimulations by respiration phase, the trigger time of each stimulation was transformed into linear phase coordinates and trials were then separated into 18° bins spanning the respiration cycle. For visualization purposes (e.g. example raster plots), trials were sometimes grouped into 36° bins. However, all statistical analysis and generation of tuning curves were performed using 18° bins. To test whether phase tuning depends on this definition (fig. S3), stimulation phase was also computed by two-phase interpolation, which assigns inhalation and exhalation half a cycle each, and as the instantaneous phase of the Hilbert transform, and the tuning analysis was repeated.

### Naris occlusion experiments

Naris occlusion was performed by applying a small amount of quick-drying silicone elastomer (Kwik-Cast) over either the contralateral or ipsilateral nostril. For each recording, the contralateral nostril was occluded first, and the single-spot stimulation paradigm was performed. Due to recording time constraints, only five spots were stimulated in this subset of experiments. Respiration through the uncovered ipsilateral nostril was verified via the pressure sensor signal. After completing the stimulation paradigm and recording a period of spontaneous activity, the Kwik-Cast was carefully removed with fine-tipped forceps, and the elastomer was then applied to the ipsilateral nostril. The same stimulation protocol was repeated under this condition. In the ipsilateral occlusion condition, successful naris occlusion was confirmed by the loss of large-amplitude respiration-evoked fluctuations in the local field potential. No gross differences in respiratory dynamics were observed between the two conditions.

### Datasets

Control PCx recordings comprised 6 recordings from 6 mice (one recording per mouse; 519 neurons). OB recordings comprised 13 recordings from 7 mice (351 neurons). TeLC-PCx recordings comprised 13 recordings from 6 mice (551 neurons). Naris-occlusion recordings comprised 6 recordings from 6 mice, in which 573 neurons were recorded under both occlusion conditions. Recordings with 60 μm spots comprised 386 neurons from 3 mice (fig. S4). Each recording used a separate acute probe insertion. Recordings were assigned to mice from the experimental records, and statistical tests that compare conditions between animals use the mouse as the unit (see Statistics).

### Spike counts

For each neuron, stimulation spot and respiratory phase bin, spikes were counted in two windows beginning at stimulus onset, 0–300 ms (approximately one respiratory cycle) and 0–70 ms, and in a 60 ms window aligned to the response latency of each cell–spot pair. The first 50 trials in each (spot, phase bin) combination were used in all analyses. Blank trials, on which no light was delivered, were assigned to phase bins in the same way, using the respiratory phase at which the stimulus would have been triggered, and served as a phase-matched reference. The 300 ms count spans the interval between pulses and so discards the timing of spikes within the response; it was used for every measure of the strength of phase tuning and for correlation, decoding and population geometry. The 70 ms count was used only to detect responses, because a 300 ms count dilutes brief responses. The latency-aligned count was used only for analyses that ask at which phase a response is strongest: preferred-phase distributions, heatmaps that order all responsive pairs by preferred phase, the alignment of spontaneous and evoked phase preferences, the dependence of preferred phase on breath duration, and the excitatory readout. The 300 ms count also includes roughly 250 ms of ongoing, respiration-locked firing, which displaces the phase at which it peaks from the phase at which the stimulus drives the neuron by about half the window width (see Aligning spontaneous and evoked phase preferences). The latency-aligned window was 60 ms long, approximately the median response duration, and began 30 ms before the pair’s response latency (see Response latency), but no earlier than stimulus onset and no later than 240 ms after it. Pairs without a latency estimate used the median latency of the neuron’s responsive spots, or the median of the condition if the neuron had none.

### Identification of responsive cell–spot pairs

For each cell–spot pair and each phase bin, evoked spike counts were compared with blank-trial counts from the same phase bin using a one-tailed Mann–Whitney U test (evoked greater than blank), separately for the 300 ms and 70 ms windows. Comparing each bin only with blank trials at the same respiratory phase controls for respiration-locked ongoing activity. A pair was classified as responsive if any phase bin in either window was significant at α = 0.05, Bonferroni-corrected for 40 tests (20 phase bins × 2 windows).

### Phase tuning and phase selectivity

Phase-tuning curves were the mean 300 ms spike count in each of the 20 stimulation-phase bins. Phase modulation was quantified by fitting the first Fourier harmonic, y(θ) = b + A cos(θ − φ), to the tuning curve. Each bin was assigned the phase at its center (9°, 27°, …, 351°). The modulation depth of the fitted cosine, A1 = (y_max_ − y_min_)/y_max_ = 2A/(b + A), typically ranges from 0 for a flat curve to 1 for a curve that falls to zero at its minimum. The angle φ of the fitted harmonic defines the preferred stimulation phase. Analyses of where preferred phases lie in the respiratory cycle used tuning curves computed in the same way from the latency-aligned count. Whether a pair was phase tuned was always decided from the 300 ms count.

To test for phase tuning, a null distribution of A1 was generated for each responsive pair by permuting the order of the 20 phase bins independently within each trial (1,000 permutations). This preserves the spike counts on every trial while destroying their relationship to phase. The p value was (1 + number of null values ≥ observed)/(1 + number of permutations) (*50*), and pairs with p < 0.05 were classified as phase tuned. Because finite trial numbers bias A1 upward, the phase selectivity index (PSI) was defined as the observed A1 minus the median of that pair’s null distribution. PSI is 0 for a pair whose tuning is no stronger than expected from trial-to-trial variability, which makes it comparable across conditions with different firing rates (fig. S1). The analyses in figs. S2 to S4 used an independently drawn null, which classified 860 of the 1,151 responsive pairs as phase tuned (858 in the main analysis).

### Phase-dependent share of response variance

To measure how much of each neuron’s response depended on stimulation phase rather than on which spot was stimulated (Fig. 1G), the 300 ms responses of each neuron with at least one responsive pair were arranged as a matrix of evoked spots × phase bins and divided by the neuron’s mean count. Matrices were computed separately from odd and even trials, and each was decomposed about its grand mean into a spot main effect, a phase main effect and a spot × phase interaction. The reliable variance of each component was the sum of the products of its odd- and even-trial estimates; because trial-to-trial noise is independent between the two halves, it does not contribute in expectation. Components were summed over the neurons of each mouse, and the phase-dependent share was (phase + interaction)/(spot + phase + interaction). Shares were compared between OB and PCx across mice with an exact two-sided Mann–Whitney test. The analysis was repeated after subtracting each neuron’s mean blank-trial count in the same phase bin, separately for odd and even trials. This single-neuron analysis differs from the partition of population responses described under Principal component analysis, which uses z-scored responses, includes blank trials and uses a different cross-validation scheme.

### Amplitude and tuning-curve shape across spots

To determine how responses to different spots differed within a neuron (Fig. 2H), neurons responsive to at least two spots were analyzed using only their responsive spots. Trials were divided into three interleaved sets. In each set, the mean 300 ms counts formed a matrix of spots × phase bins, which was divided by the neuron’s mean count and decomposed as described above. The phase main effect in the first set defined the neuron’s shared tuning curve. Reliable variance was the sum of the products of the estimates from the second and third sets, to which trial-to-trial noise does not contribute in expectation.

Variance due to response amplitude was the spot main effect plus the part of the spot × phase interaction that lay along the shared tuning curve. The rest of the interaction was attributed to tuning-curve shape. For spots whose tuning in the first set was opposite to the shared curve, the entire interaction was attributed to shape. The shared tuning curve itself is the same for every spot and was excluded. Variances were summed over the neurons of each mouse and expressed as percentages of the total variance between spots.

### Tuning-curve heatmaps

Heatmaps of phase-tuning curves were cross-validated to prevent sorting on noise. Heatmaps that order responsive pairs by preferred phase, including the naris-occlusion heatmaps, used the latency-aligned count. Trials in each phase bin were divided into odd and even trials; rows were ordered by the preferred phase estimated from odd trials, or, for pairs that were not phase tuned, by the phase of the odd-trial maximum, and the even-trial tuning curve was displayed divided by its mean, so that all rows share one color scale. Pairs with fewer than 10 trials per bin were excluded. For naris occlusion (Fig. 5G), rows were ordered by preferred phase under contralateral occlusion estimated from held-out trials, or by the phase of the held-out maximum for pairs not tuned under contralateral occlusion, and the same row order was applied to ipsilateral responses. Heatmaps of spontaneous activity (Figs. 4B, 4G and 5D) were cross-validated in the same way using odd and even respiratory cycles. For display, evoked tuning curves were smoothed along phase with a circular Gaussian (σ = 0.6 bins); in heatmaps of cell–spot pairs, groups of four adjacent rows were averaged and rows were then smoothed across the sort order with a circular Gaussian (σ = 1 row). Color scales were compressed about a rate/mean of 1 with a power law (exponent 1.15), which de-emphasizes small deviations from the mean.

### Across-spot tuning correlation

Input invariance of phase tuning was measured in neurons responsive to at least two spots, with at least 10 trials per (cell, spot) combination. For each responsive (cell, spot) combination, tuning curves were computed separately from odd and even trials and smoothed with a circular Gaussian (σ = 0.5 bins). Three correlations were computed, all between split-half curves so that each carries the same noise: (i) the within-spot correlation between odd- and even-trial curves at the same spot in the same neuron, which sets the ceiling for any tuning-curve correlation; (ii) the across-spot correlation between curves at different responsive spots in the same neuron, averaged over the four half-by-half combinations; and (iii) a control correlation, computed as in (ii) but with each curve taken from a different neuron in the same experiment, using one odd–even combination per pair. Input invariance was expressed as the ratio of the mean across-spot correlation to the mean within-spot correlation.

The control was generated by permuting, within each experiment and spot, which neuron’s curves occupied that spot, and recomputing every across-spot pair (1,000 permutations). This null tests whether tuning is specific to the neuron rather than shared by the population; it rises where preferred phases are clustered, because unrelated neurons then have similar tuning. Confidence intervals were obtained by a two-stage bootstrap over experiments and then neurons (1,000 draws), with the ceiling and across-spot correlations computed from the same draws.

### Population correlation structure

For each condition, trial-averaged population response vectors were computed for every (spot, phase bin) combination, and each neuron’s responses were mean-centered across combinations. Pearson correlations were computed between all pairs of population vectors. Spot identity is arbitrary across neurons in a pseudopopulation, whereas anterior spots evoke larger responses than posterior spots in every neuron; to prevent this shared gradient from dominating the correlation structure, spot labels were permuted independently within each neuron on every draw, and the correlation matrices shown are averages over draws. Correlation as a function of phase separation was obtained by averaging within-spot entries at each circular separation (18°–180°). A floor was generated by permuting phase bins independently within each (neuron, spot) combination (1,000 draws), which removes phase tuning while preserving each neuron’s response magnitude at each spot. Confidence intervals were obtained by bootstrapping neurons (1,000 draws), and the difference between conditions at 180° was tested using the bootstrap distributions of the difference. Each of 1,000 draws used 200 neurons sampled with replacement.

### Population decoding

Decoders were linear support vector machines (LinearSVC, scikit-learn; C = 0.1) trained on pseudopopulations pooled across experiments. Each observation was the vector of 300 ms spike counts evoked on one trial at one (spot, phase bin), and the label was the phase bin or the spot. On each draw, a random subset of neurons was selected without replacement, and spot labels were permuted independently within each neuron, as above. Performance was estimated with five-fold cross-validation in which folds were grouped by trial, so that the 20 phase-bin observations sharing a trial index were never split between training and test sets, and features were standardized across all trials before cross-validation, without reference to the labels. Phase-decoding accuracy counted a prediction within ±1 phase bin of the true bin as correct (chance, 15%); spot identity was scored exactly (chance, 1/number of spots). Spot decoders were trained on observations from all phases together. Null distributions were obtained by running the same pipeline with labels permuted. Accuracy is reported as the mean across draws with a 2.5th–97.5th percentile confidence interval. Comparisons between two decoders were made on the paired draw distributions and are reported as the confidence interval on the difference with a two-sided bootstrap p value.

Decoders were used to test generalization across spots in control PCx (Fig. 2G) and for the naris-occlusion experiments (Fig. 5J and K), in which the same neurons were recorded under both conditions.

To test whether the population representation of phase generalized across spots, phase decoders were trained on all but one spot and tested on the withheld spot, rotating through the ten spots. For comparison, decoders were trained on all ten spots and tested on held-out trials of the same spots by five-fold cross-validation, which approximately matches the amount of training data. Features were standardized using the training spots when a spot was withheld, and across all trials for the comparison decoders. Null decoders were trained on shuffled phase labels and tested on the withheld spot. Each draw used 200 neurons (200 draws). Error was the circular difference between the predicted and true phase bins, and mean absolute errors were averaged over phases and draws.

### Principal component analysis and variance partitioning

Population geometry was analyzed on pseudopopulations of trial-averaged responses to 11 spots (10 evoked spots and blank) × 20 phase bins, with each neuron z-scored using the mean and SD of its full-trial-average responses. Trial averages contain averaging noise, which inflates every variance and falls mostly into the phase × spot interaction. All quantities were therefore cross-validated. On each draw, the 50 trials in each (neuron, spot, phase bin) were split at random into a fitting set (25 trials) and two held-out sets (12 and 13 trials). Principal components were computed from the fitting-set averages, and both held-out sets were projected onto them. The reliable variance of each component was estimated as the cross-product of its two held-out projections, whose noise is independent; this estimate is unbiased by averaging noise. Within each draw, components were then ranked by their share of reliable variance, so that PC1 carries the most reliable variance.

Each component’s response vector was partitioned exactly into a grand mean, a phase effect, a spot effect and a phase × spot interaction, and the reliable variance of each part was estimated from the held-out cross-product. Shares are reported as fractions of reliable variance. The same partition was applied to each neuron’s full response vector and summed across neurons to give whole-population shares, with 95% confidence intervals from a bootstrap over mice (1,000 draws). Each draw used the same number of neurons in both conditions (397, the smallest group that relabeling mice between conditions could produce), and spot labels were permuted within each neuron, as above. Permutation distributes the interaction over more components. With the recorded spot labels, the interaction accounted for 3.4% of reliable variance across the first 12 components, compared with 1.2% after permutation; across all components it accounted for 16.3% in both cases. Per-component shares are medians over 1,000 draws.

Ring geometry was measured on the spot-averaged trajectory of evoked responses through the plane of the two components with the most reliable phase variance on each draw (PC1 and PC2 in control PCx; in TeLC-PCx, PC1 and the eleventh component in most draws). Circularity was √(λ2/λ1), where λ1 ≥ λ2 are the eigenvalues of the 2 × 2 covariance of the 20 phase points computed as the symmetrized held-out cross-product. Figures show held-out responses projected onto axes computed from the fitting set.

Circularity was compared between control and TeLC-PCx at the level of mice. Each mouse’s circularity was computed from all of its neurons and averaged over 20 cross-validated draws, and condition labels were permuted exactly across mice (all 924 assignments of 12 mice into two groups of 6; smallest attainable p, 0.002). Confidence intervals are mouse bootstraps of the mean of mouse values.

### Phase discriminability of an excitatory readout

To ask how well a downstream neuron receiving excitatory input could discriminate stimulation phase (Figs. 3J and 4I), readout units were synthesized from the recorded populations. Responses were spike counts in a 60-ms window aligned to each cell–spot pair’s response latency (window start, latency − 30 ms, bounded between 0 and 240 ms after stimulus onset; first 50 trials per spot and phase bin). Pairs without a latency estimate used the cell’s median latency across its responsive spots, or the condition median if the cell had none. For Fig. 3J, 200 neurons were selected on each of 100 draws. For Fig. 4I, 60 phase-locked neurons were selected on each of 200 draws, and the matched control neurons were chosen so that their spontaneous preferred phases followed the distribution in TeLC-PCx. On each draw, trials were split in half into training and test sets by trial label. For each target phase θ and each separation Δ (18°–180°, in both directions), a diagonal-covariance linear discriminant with non-negative weights was fitted on training trials to distinguish responses at θ from responses at θ ± Δ. With d_i_ the difference in mean response of neuron i between the two phases and s_i_ its pooled within-phase SD, weights were a_i_ = max(d_i_, 0)/s_i_^2^. This is the optimal diagonal discriminant under the non-negativity constraint, so no optimizer or regularization was required. Variances were floored at the 5th percentile of non-zero training variances, and contrasts with fewer than 5 trials per phase were excluded. Signed d′ of the projected responses was measured on held-out trials. Peak discriminability at θ was the maximum held-out d′ across separations. Confidence intervals were obtained by bootstrapping the median over draws (1,000 iterations).

### Spontaneous phase locking

To assess spontaneous phase-locking, spikes occurring during the period of spontaneous activity recorded at the end of each experiment were binned by respiration phase. Neurons were classified as “phase locked” if the observed distribution of spikes differed significantly from a distribution that was randomly shuffled relative to the respiration phase. This distribution was derived by randomly shuffling the order of respiratory cycles within the spontaneous activity recording period. For each neuron, 100 different spike-phase histograms were computed from 100 different shuffles. The 2.5th and 97.5th percentile of spike density at each phase were then used to calculate the 95% confidence interval for random phase locking. Cells with more than 5% of their spikes and at least two consecutive bins exceeding this interval were classified as significantly phase-locked.

To calculate the mean firing rate in each phase bin, the proportion of time spent in each bin was computed by binning the linearly interpolated respiration trace recorded during the spontaneous activity period into twenty 18° bins spanning the respiration cycle. Mean respiration duration was then assessed by calculating the time between each inhalation over the full trace. Average bin duration was derived by multiplying the mean respiration duration by the proportion of time spent in each bin. To determine the firing rate in each bin, for each cell, the phase-binned spike counts were divided by the total number of respirations occurring across the spontaneous activity period and then divided by the mean bin duration.

Spontaneous phase selectivity (A1) and preferred phase were computed from each neuron’s 20-bin spontaneous tuning curve as described above for evoked responses. Population concentration of preferred phases was quantified as the mean resultant length R across phase-locked neurons, which is 0 when preferred phases are uniformly distributed and 1 when all neurons prefer the same phase. The reliability of spontaneous preferred phases was assessed by computing them separately from odd and even respiratory cycles of the spontaneous recording (fig. S6). Drift was assessed by comparing preferred phases between the first and last quarters of the recording, using the difference between the first and second quarters as the sampling-noise reference.

### Respiratory cycle duration

Respiratory cycle durations were measured as the intervals between successive inhalation onsets. The median cycle duration was computed for each mouse and used to convert phase to time in that mouse’s data.

### Dependence on breath duration

To test whether phase tuning depends on breath duration (fig. S2), each stimulus was assigned the duration of the breath in which it was delivered, measured between the inhalation onsets that bracketed it. Within each (spot, phase bin), the 50 trials were sorted by breath duration and divided into five bins of 10 trials, and tuning curves, A1 and preferred phase were computed within each bin for phase-tuned pairs. Preferred phase was measured from the latency-aligned count and A1 from the 300 ms count. Similarity of preferred phase between bins was corrected for trial-to-trial variability. Each bin was split at random into two halves and preferred phase was estimated in each half; similarity was the mean cosine of the preferred-phase difference between halves of two different bins, divided by the geometric mean of the same quantity within each of the two bins, averaged over 10 random splits. To distinguish tuning to phase from tuning to time since inhalation onset, the stimulation phase φ of each trial was rescaled to φ × (T/T_re_f)_α_, where T is the duration of the breath on that trial and Tref is the median across that pair’s trials. For each value of α from −0.5 to 1.5, a one-harmonic curve was fitted to each pair’s latency-aligned counts by least squares, and the reduction in squared error, divided by the pair’s mean count, was summed across pairs. The phase-to-time index is the value of α that maximized this sum; 0 corresponds to tuning to phase and 1 to tuning to time. In simulated neurons with the recorded tuning, spike counts and breath durations, the method recovered known indices between 0 and 1 to within 0.02. To include response latency, φ was first advanced by 360° × latency/T. For spontaneous firing, the same fit was applied to each phase-locked neuron’s firing rate in ten bins of breath duration and 20 phase bins, weighted by the time spent in each bin, for breaths of 100 to 1,500 ms, and every neuron was given equal weight. Confidence intervals were obtained by bootstrap over mice and then over pairs or neurons (2,000 resamples).

### Response latency

For each responsive cell–spot pair, spikes from the first 50 trials of every phase bin in which the pair was significantly responsive were pooled into one peristimulus time histogram (PSTH; 1 ms bins) and smoothed with a Gaussian kernel (σ = 2 ms). The baseline was the mean and SD of the phase-matched blank-trial PSTH, built the same way, over the 100 ms before stimulus onset. Latency was the first time within 300 ms of stimulus onset at which the PSTH reached baseline + 0.5 × (peak − baseline). Pairs whose peak did not exceed baseline + 3 SD were assigned no latency. Split-half estimates used odd and even trials.

### Aligning spontaneous and evoked phase preferences

For this analysis (Fig. 4E and F), stimulus-phase tuning curves were computed from the latency-aligned count (see Spike counts). A 300 ms count sums the neuron’s ongoing, respiration-locked firing over most of a respiratory cycle and therefore displaces the tuning curve by about half the window width, as confirmed on blank trials, where no stimulus was delivered. Preferred phase was the phase of the first Fourier harmonic. The phase offset was the circular difference between each neuron’s spontaneous preferred phase and the evoked preferred phase of the pair, computed for spontaneously phase-locked neurons.

To correct for response latency, each tuning curve was shifted forward by the pair’s latency converted to an integer number of phase bins using the median respiratory period of that experiment. Permuting latencies among pairs preserves the distribution of latency corrections but disrupts the correspondence between each pair’s latency and its phase offset. Alignment was therefore quantified as the concentration (mean resultant length) of offsets, compared with a null in which latencies were permuted among pairs within each experiment (1,000 permutations).

### Preferred-phase distributions

Preferred stimulation phases were taken from the latency-aligned count, over pairs phase tuned in the 300 ms count. Departure of preferred stimulation phases from uniformity was quantified with Kuiper’s V, computed separately for each mouse over its phase-tuned pairs. Kuiper’s V is positive even for uniformly distributed phases and increases as the number of phases falls (approximately as 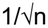), so each mouse’s V was corrected by subtracting the mean V of 4,000 sets of the same number of uniformly distributed phases. Mice with fewer than five tuned pairs were not analyzed. Chance-corrected values were compared between conditions with an exact two-sided Mann–Whitney test, with the mouse as the unit (Fig. 3F). Pairs from the same mouse are not independent, so a test on individual pairs would be anticonservative. The same procedure was applied to the preferred phases of spontaneous firing of phase-locked neurons (Fig. 4H), and coverage of the cycle was additionally described by the occupancy of the least occupied of the 20 phase bins (Fig. 1H).

### Naris occlusion analyses

Naris-occlusion data were analyzed with the same pipelines as the other datasets, with 5 evoked spots. Because the same neurons were recorded under both conditions, comparisons were paired. Unless stated otherwise, per-mouse values were compared with two-sided Wilcoxon signed-rank tests (n = 6 mice; the smallest attainable p is 0.031). Decoders used 200 neurons per draw (200 draws), and p values were computed from the paired draw distributions.

### Comparisons of spontaneous activity between conditions

Because condition is a property of the mouse, comparisons of spontaneous phase selectivity and population concentration R between control and TeLC-PCx permuted experiment labels between conditions (2,000 permutations), with confidence intervals from a two-stage bootstrap over experiments and neurons (2,000 draws). The fraction of phase-locked neurons was compared across experiments with a Mann–Whitney U test.

### Odor responses

We analyzed a set of previously published recordings from the lab (*25*) available on the Dryad repository (https://doi.org/10.5061/dryad.j0zpc86g2). Detailed experimental procedures can be found in the previous publication. Briefly, extracellular recordings were made from populations of neurons in PCx of awake, head-fixed, Ntng1-Cre mice. Ten different monomolecular odorants at 1% v/v and a mineral oil control were presented through a custom-built olfactometer while recording respiration using an external pressure sensor. One-second-long odor pulses were triggered on exhalation and neural responses were aligned to the onset of the following inhalation. One experiment was eliminated from the dataset due to inconsistencies in data formatting compared to all other experiments.

### Phase alignment of odor responses

To align odor responses by respiration phase, a Hilbert transform was used to identify inhalations, and respiration phase was estimated by linearly interpolating between each inhalation. Each spike time was then converted to its corresponding respiration phase. For each trial, the inhalation-start times of the 20 respirations surrounding trial onset (10 pre- and 10 post-) were identified, and spike phase (in radians) relative to odor onset was defined as:

Relative spike-phase = ϕ + 2πn where ϕ is the assigned respiration phase in radians, and n is the cycle number ranging from -10 to 10.

To calculate PSTHs as a function of respiration phase, the phase-aligned spikes were binned into 0.05 radian bins and the number of spikes in the bin was divided by bin width to estimate the instantaneous rate in spikes/radian. The resulting histogram was smoothed with a Gaussian kernel with a standard deviation that was updated on a trial-by-trial basis to estimate a 10 ms window given the average breathing rate on the given trial. The PSTHs were then multiplied by 2π to convert to spikes/cycle and divided by the mean respiration cycle length of the trial (in seconds) to convert to spikes/s.

### Individual cell–odor responses

For each cell, significantly activated cell-odor pairs were identified by comparing the trial-by-trial distribution of spikes over the first full respiration cycle for each odor with the mineral oil control. The auROC between these distributions was calculated using the U-statistic of the Wilcoxon rank-sum test. Cells with an auROC > 0.5 and a p-value < 0.01 (Wilcoxon rank-sum test) were classified as significantly odor-activated.

### Circular statistics

Mean spike phase was calculated by taking the circular mean of spikes in the first respiration cycle after odor inhalation, then taking the circular mean of this metric across trials with at least one spike. The circular mean was efined as 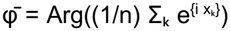 and the circular standard deviation as 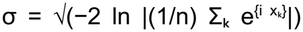, as defined in Mardia and Jupp (*51*). The mean resultant length was 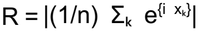. Consistency of response phase across odors (Fig. 6D) was assessed in neurons responding to at least three odors: the circular standard deviation of each neuron’s response phase across odors was averaged across neurons and compared with a null in which response phases were shuffled across neurons, preserving each neuron’s number of odors (1,000 shuffles).

### Statistics

Brackets denote 95% confidence intervals; interquartile ranges are labeled as such. Confidence intervals on bootstrapped quantities are percentile intervals; intervals on per-mouse or per-experiment means, where n is small, are t-based on the sample standard deviation. Unless stated otherwise, bootstraps were two-stage, resampling experiments with replacement and then neurons with replacement within each drawn experiment, because neurons from the same recording share respiration and recording conditions. Permutation p values include the +1 correction of Phipson and Smyth (*50*), so that p cannot be zero; two-sided p values are bounded below by 2/(number of permutations + 1), and when an observed statistic exceeded every permutation p is reported as an inequality at that floor. Comparisons between conditions that differ between animals used mouse- or experiment-level permutation where the number of animals allowed it.

Analyses of pooled pseudopopulations (decoding, population correlation and principal component geometry) used neurons as the unit. Tests are two-sided unless stated otherwise. Paired comparisons of per-mouse values used exact two-sided Wilcoxon signed-rank tests; with 6 mice the smallest attainable p is 0.031. Per-mouse values from separate groups of mice (OB and PCx) were compared with exact two-sided Mann–Whitney tests; with 7 and 6 mice the smallest attainable p

