## Supplementary Figures for "A cortical rate code for the identity and timing of sensory inputs"

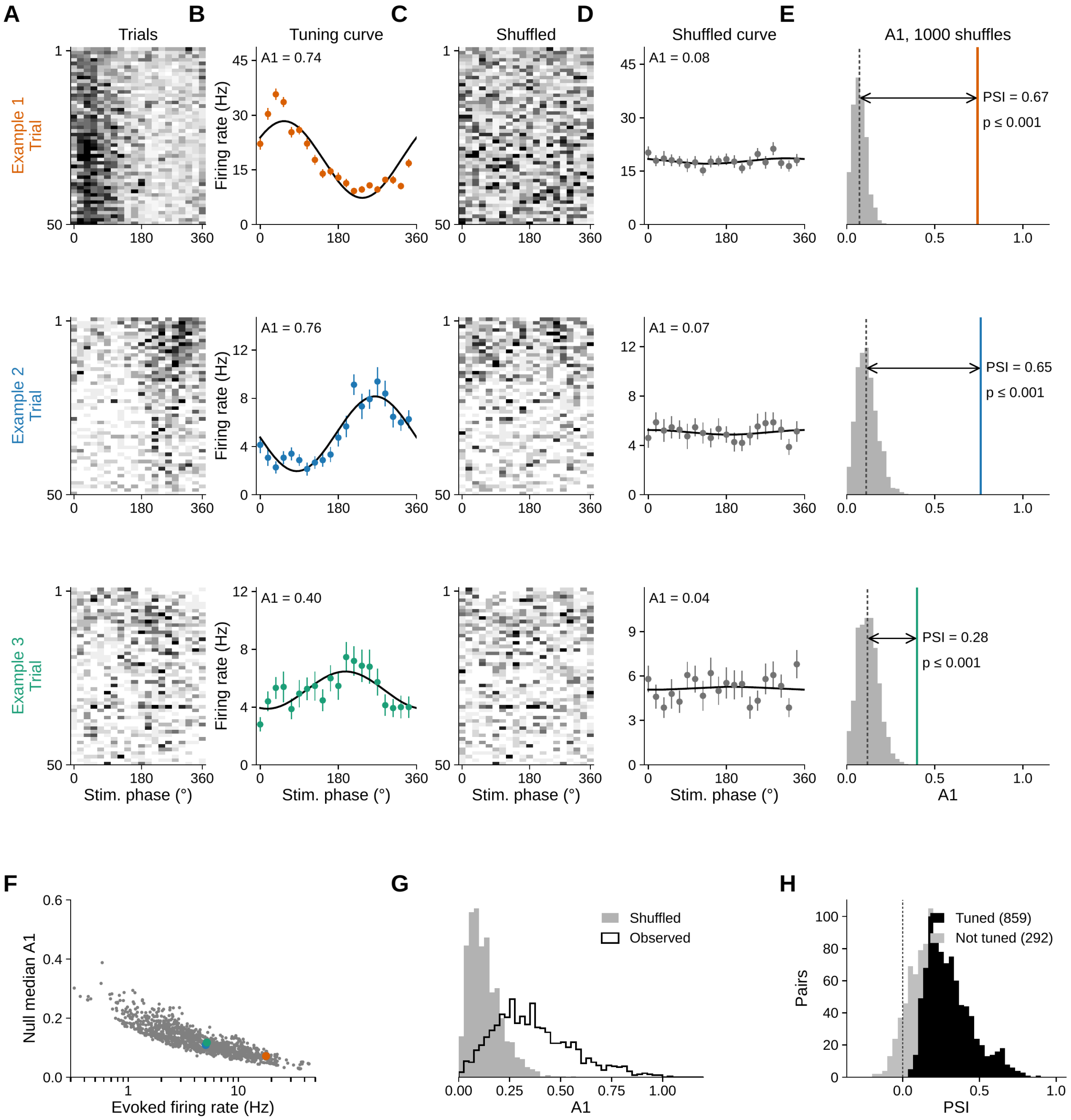


**Figure S1. Measuring phase tuning: tuning curve, shuffle null and phase selectivity index.**

Each responsive cell–spot pair’s tuning curve was its mean 300 ms spike count in each of 20 stimulation-phase bins (50 trials per bin). Phase modulation was measured as A1, the modulation depth of the first-harmonic cosine fit to the tuning curve. Because trial-to-trial variability alone produces some modulation, A1 was compared with a null distribution generated by shuffling phase-bin labels, and the phase selectivity index (PSI) was defined as A1 minus the median of that null.

**(A)** Spike counts for each trial (rows) and stimulation-phase bin (columns) for three example pairs from control PCx; darker, more spikes. Examples 1 and 2 respond strongly, fire little spontaneously (1.4 and 0.2 Hz) and prefer different phases (55° and 264°). Example 3 is representative of tuned pairs: its A1 (0.40), PSI (0.28) and evoked firing rate (5.2 Hz) are close to the tuned-pair medians. **(B)** Tuning curves (mean ± SEM) with the first-harmonic fit (black). **(C)** The same counts after phase-bin labels were shuffled independently within each trial row. **(D)** Tuning curves of the shuffled counts in C, with their fits. **(E)** A1 from 1,000 shuffles (gray). Dotted line, null median; colored line, observed A1. PSI is the difference between them. p, right-tailed permutation p with +1 correction; $p \leq 0.001$ is the smallest value attainable with 1,000 shuffles. **(F)** Null median A1 against evoked firing rate for all responsive pairs ($n = 1,151$; colored points, examples). Shuffled tuning curves of pairs with low firing rates are noisier and therefore more modulated by chance ($r = -0.87$ against log firing rate), which is why PSI rather than A1 is compared across pairs and conditions. **(G)** Observed A1 (black outline) and shuffled A1 (gray; one shuffle per pair) across responsive pairs. Medians, 0.34 and 0.11. **(H)** PSI of responsive pairs that were (black) or were not (gray) significantly phase tuned ($p < 0.05$). Medians, 0.28 and 0.05; median across all responsive pairs, 0.220 (Fig. 1F). The null was redrawn for this figure and classified 859 pairs as tuned (858 in the main analysis).

Control PCx, 6 mice.

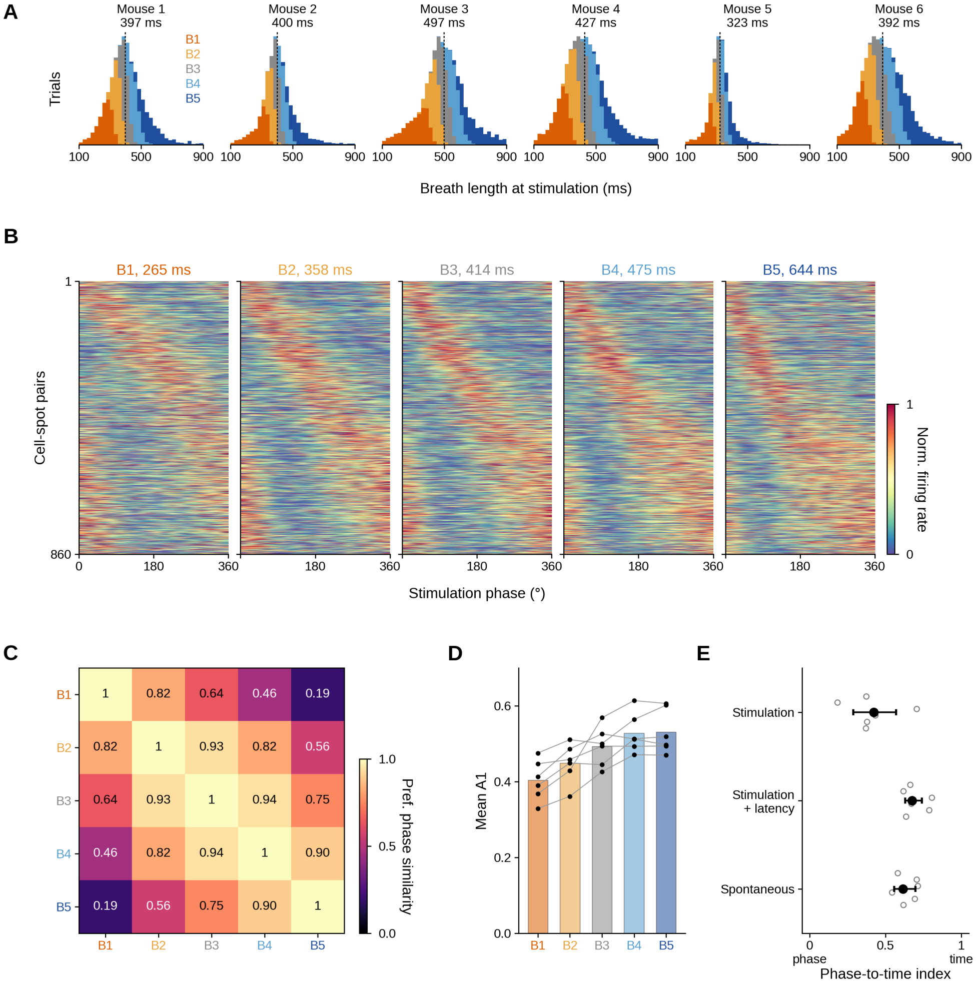


**Figure S2. Phase tuning across breath durations.**

Breath duration varies from cycle to cycle. If PCx neurons responded at a fixed delay after inhalation onset rather than at a fixed respiratory phase, that delay would fall at a later phase in short breaths than in long ones, and preferred phase would shift with breath duration. We therefore compared tuning across breath durations. Within every spot and phase bin, the 50 trials analyzed were divided into five bins of 10 trials by the duration of the breath in which the stimulus was delivered, from B1 (shortest) to B5 (longest; mean duration 265, 358, 414, 475 and 644 ms). Preferred phase was measured in the 60 ms window aligned to each pair’s response latency (B, C and E), and A1 from the 300 ms count (D).

**(A)** Duration of the breath in which each stimulus was delivered, for each control mouse, colored by breath-duration bin. Dotted line, median. Durations are trial-weighted, so longer breaths, which contain more stimuli, are over-represented relative to a per-breath distribution. **(B)** Cross-validated tuning curves of phase-tuned cell–spot pairs ($n = 860$) in each bin, sorted by preferred phase in the other four bins. **(C)** Similarity of preferred phase between bins, corrected for trial-to-trial variability. Each bin was split at random into two halves (5 trials per phase bin) and preferred phase was estimated in each half. Similarity is the mean cosine of the preferred-phase difference between halves of two different bins, divided by the geometric mean of the same quantity within each of the two bins, averaged over 10 random splits. A value of 1 indicates the same preferred phase up to measurement noise; 0 indicates unrelated preferred phases. Within-bin values were 0.55, 0.62, 0.63, 0.63 and 0.55 for B1 to B5. Adjacent bins from B2 to B5 were highly similar (B2–B3, 0.93 [95% CI 0.90, 0.97]; B3–B4, 0.94 [0.91, 0.97]; B4–B5, 0.90 [0.85, 0.93]), and similarity declined as the difference in breath duration increased (B2–B5, 0.56 [0.46, 0.65]). The shortest and longest breaths were least similar (B1–B5, 0.19 [0.05, 0.33]). **(D)** Mean A1 in each bin: 0.40, 0.44, 0.49, 0.52 and 0.52 for B1 to B5. A1 was lower in B1 than in B2 in all six mice ($p = 0.031$, Wilcoxon signed-rank test across mice, the smallest p attainable with six mice).

**(E)** Phase-to-time index, which places tuning on a scale from respiratory phase (0) to time since inhalation onset (1; Methods). Filled circles, estimate with 95% CI; open circles, individual mice. Stimulation tuning, 0.42 [0.29, 0.57] ($n = 860$ pairs); stimulation tuning with each pair’s response latency included, 0.68 [0.63, 0.74] ($n = 847$ pairs with a measured latency); spontaneous firing, 0.61 [0.56, 0.70] ($n = 341$ phase-locked neurons). Without the shortest fifth of breaths, the values were 0.22 [0.15, 0.34], 0.60 [0.54, 0.69] and 0.58 [0.51, 0.69]. Preferred phase therefore shifted with breath duration by an amount intermediate between that expected for tuning to phase and for tuning to time.

(D) Bars, mean across mice; points and lines, individual mice ($n = 6$). Confidence intervals, two-stage bootstrap over mice and then pairs (2,000 resamples).

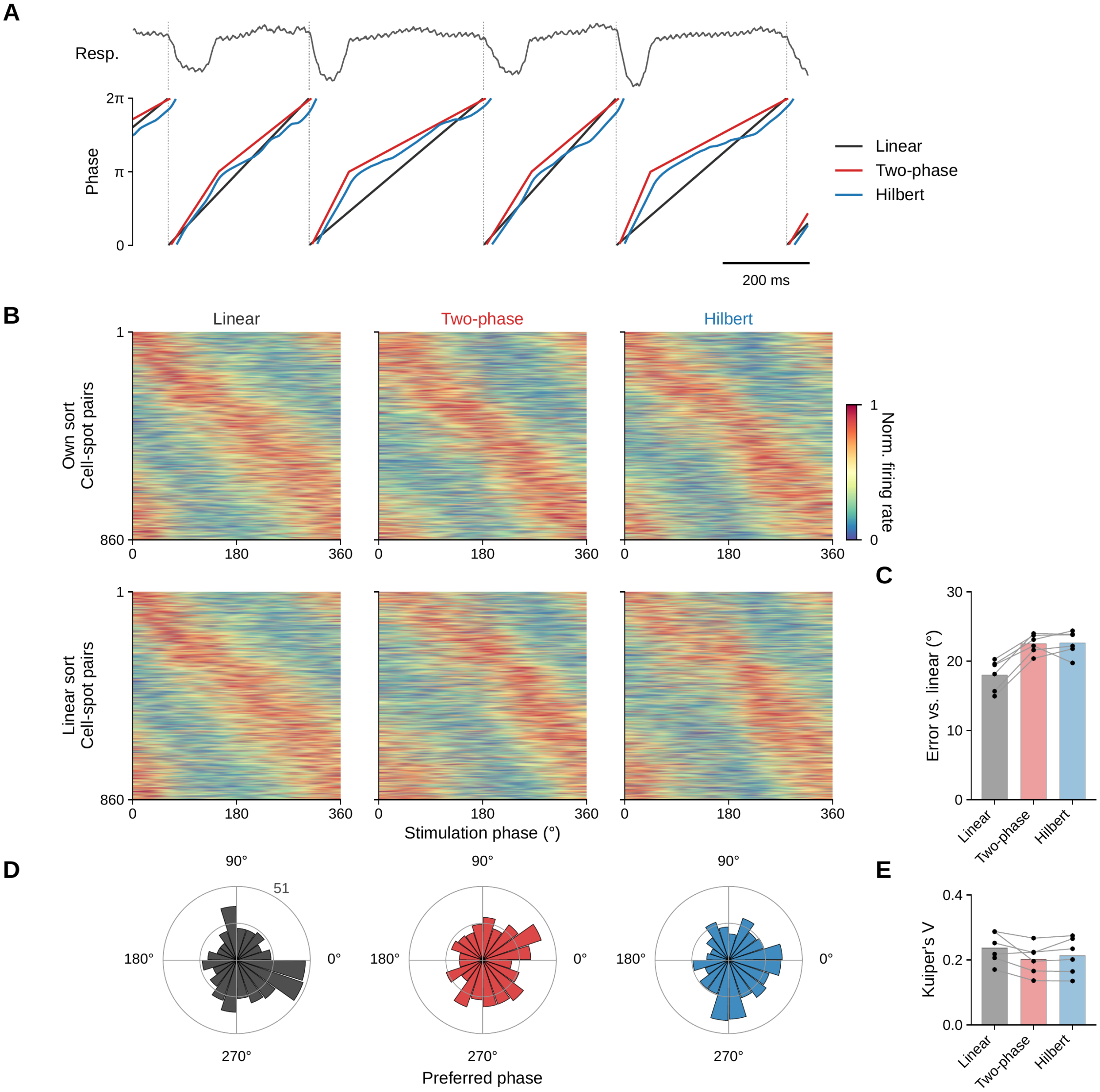


**Figure S3. Phase tuning does not depend on the method used to estimate respiratory phase.**

Throughout the paper, respiratory phase was assigned by linear interpolation between successive inhalation onsets, which assumes that phase advances at a constant rate within each breath. Inhalation and exhalation differ in duration, and other definitions of phase follow the respiratory waveform more closely. If phase tuning depended on this choice, it would weaken or change under other definitions. We recomputed stimulation phase with two alternatives and repeated the tuning analysis.

**(A)** Respiration (top) over four breaths and the phase assigned to it by linear interpolation between inhalation onsets (black), a two-phase interpolation that assigns inhalation and exhalation half a cycle each (red), and the Hilbert transform (blue). Dotted lines, inhalation onsets. The methods disagree mainly in where they place mid-cycle phases; on average, the two-phase and Hilbert estimates lead linear interpolation by 43° and 18°. **(B)** Cross-validated tuning curves of phase-tuned cell–spot pairs ($n = 860$) with stimulation phase computed by each method, sorted by each method's own preferred phase (top) or by the preferred phase under linear interpolation (bottom). **(C)** Error in preferred phase relative to linear interpolation, per mouse, for the 560 pairs that were responsive and tuned under all three methods. Each method's tuning curve from one half of the trials was re-binned onto the linear phase axis and compared with the linear tuning curve from the other half. The linear bar compares the two halves under linear interpolation alone and sets the error expected without any change of method (18.0° [95% CI 15.9, 20.1]). Changing the method added 4.8° [2.8, 6.6] for two-phase interpolation and 5.1° [2.7, 7.1] for the Hilbert transform (22.8° and 23.1°). The added error was positive in all six mice for both methods ($p = 0.031$, Wilcoxon signed-rank test across mice) but small relative to chance (90°). Tuning was at least as common under the alternative methods: 74.7% (linear), 80.0% (two-phase) and 79.0% (Hilbert) of responsive pairs were phase-tuned. **(D)** Preferred phases of the 560 pairs under each method. **(E)** Kuiper's V for the preferred-phase distributions in D, per mouse: linear, 0.237 [0.188, 0.286]; two-phase, 0.202 [0.153, 0.251]; Hilbert, 0.213 [0.154, 0.271] (mean across mice, 95% t interval). Neither alternative differed from linear interpolation ($p = 0.063$ and $p = 0.31$, Wilcoxon signed-rank test across mice), so coverage of the respiratory cycle does not depend on how phase is defined.

(C and E) Bars, mean across mice; points and lines, individual mice ($n = 6$). Confidence intervals in C, two-stage bootstrap over mice and then pairs (2,000 resamples).

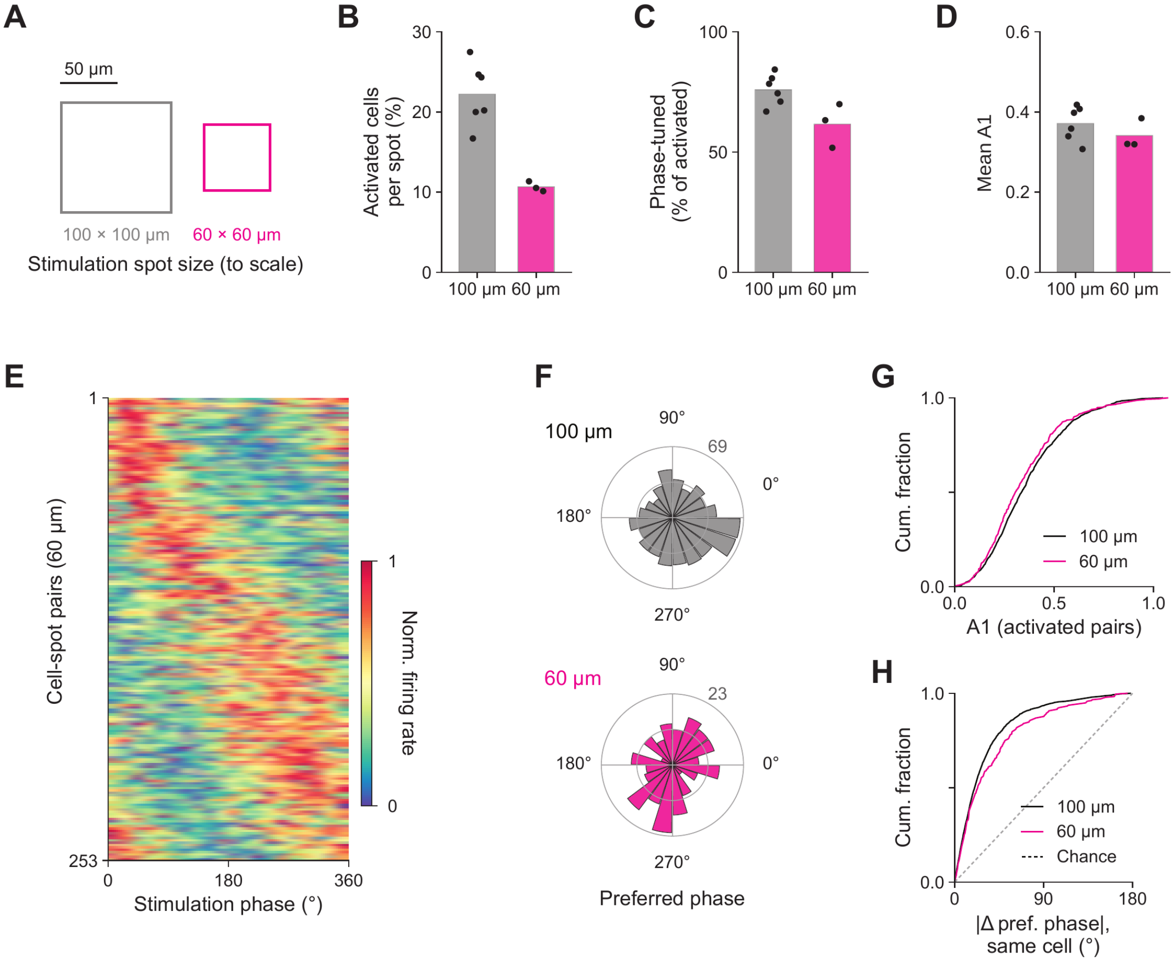


**Figure S4. Phase tuning evoked by stimulating smaller spots, approximating single glomeruli.**

The 100 × 100 µm spots used throughout may activate more than one glomerulus. Phase tuning could then arise from combining inputs from neighboring glomeruli that are active at different times in the respiratory cycle. To test whether input from a single glomerulus is sufficient, we stimulated 60 × 60 µm spots, which approximate the size of one glomerulus, in a separate cohort of mice.

**(A)** Stimulation spot sizes, to scale. **(B)** Percentage of neurons activated by each spot, averaged across spots. 60 µm, 10.6% [95% CI 9.6, 11.9]; 100 µm, 22.2% [18.7, 25.4] ($p = 0.012$, exact permutation of mouse labels; 84 arrangements, so p cannot be smaller than 0.012). **(C)** Percentage of responsive pairs that were phase-tuned. 60 µm, 61.9% [51.4, 70.7]; 100 µm, 74.7% [69.1, 81.6] ($p = 0.036$). **(D)** Mean A1 of responsive pairs. 60 µm, 0.344 [0.307, 0.386]; 100 µm, 0.364 [0.333, 0.404] ($p = 0.29$). **(E)** Cross-validated tuning curves of phase-tuned pairs evoked by 60 µm spots ($n = 253$), sorted by preferred phase. **(F)** Preferred phases of tuned pairs evoked by 100 µm (top; $n = 860$) and 60 µm spots (bottom; $n = 253$). Kuiper's V, 0.100 and 0.098. **(G)** Cumulative distributions of A1 for responsive pairs. **(H)** Absolute difference in preferred phase between spots that drove the same neuron. 60 µm, mean 38.0° (237 spot pairs from 62 neurons); 100 µm, 30.6° (1,659 spot pairs from 181 neurons). Both were far smaller than a null in which neuron labels were shuffled within each mouse (60 µm, 84.8° [77.7, 91.4]; 100 µm, 86.4°; $p \leq 0.001$ for each, 1,000 permutations). Dashed line, chance (90°). Smaller spots activated fewer neurons, and a smaller fraction of the responses they evoked were tuned. The strength of phase modulation across responsive pairs did not differ between spot sizes. Phase tuning therefore does not require activation of a large group of glomeruli.

60 µm, 386 neurons in 3 mice; 100 µm, 519 neurons in 6 mice. (B to D) Bars, mean across mice; points, individual mice. Confidence intervals, two-stage bootstrap over mice and then pairs. Tests compare mouse-level values.

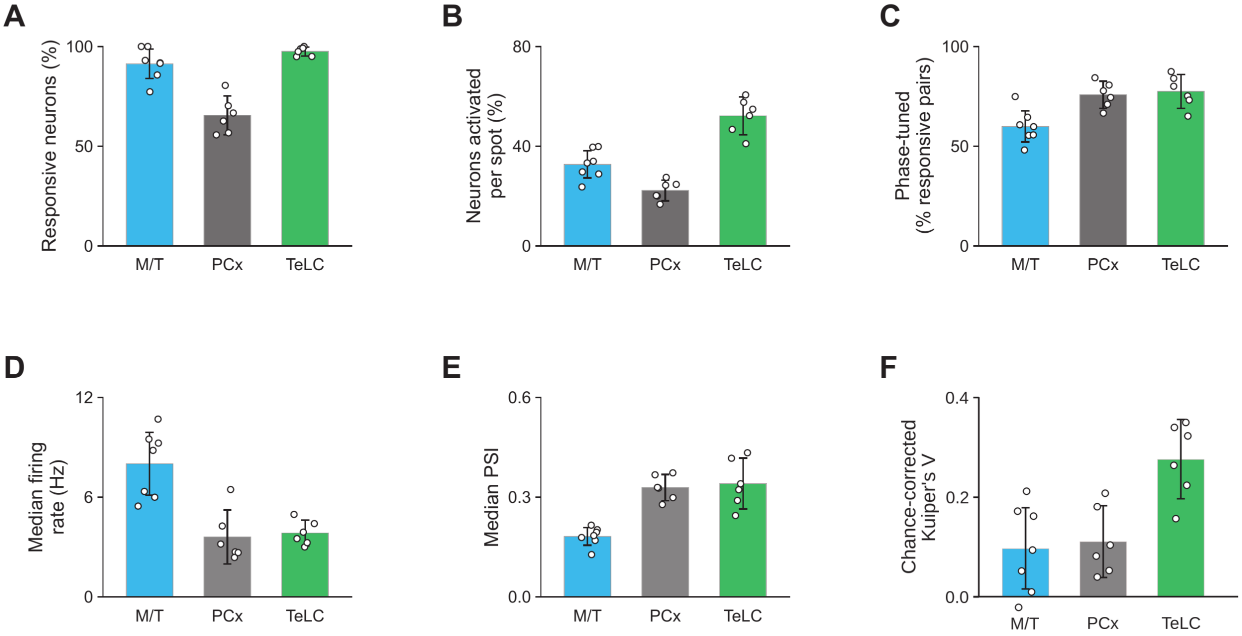


**Figure S5. Responses in individual mice.**

Pooled analyses weight each mouse by the number of neurons recorded from it. Here each measure is computed separately for each mouse, with recordings from the same mouse pooled. M/T cells (OB), 7 mice, 13 recordings, 351 neurons; control PCx, 6 mice, 519 neurons; TeLC-PCx, 6 mice, 13 recordings, 551 neurons. Values are mean across mice [95% t interval]. Conditions were compared with exact permutation tests on mouse labels (OB versus control PCx, 1,716 arrangements; control versus TeLC-PCx, 924 arrangements).

**(A)** Percentage of recorded neurons responsive to at least one spot. OB, 91.3% [84.0, 98.7]; control PCx, 65.4% [55.7, 75.1]; TeLC-PCx, 97.6% [95.3, 99.8]. OB versus control, $p = 0.002$; control versus TeLC, $p = 0.002$. **(B)** Percentage of neurons activated by each spot, averaged across spots. 32.7% [27.3, 38.1], 22.2% [18.1, 26.4] and 52.2% [44.6, 59.8]; $p = 0.005$ and $p = 0.002$. **(C)** Percentage of responsive cell–spot pairs that were phase-tuned. 59.9% [52.1, 67.6], 75.8% [69.0, 82.6] and 77.5% [69.0, 86.0]; $p = 0.006$ and $p = 0.69$. **(D)** Median of the mean firing rates of responsive neurons. 8.02 Hz [6.13, 9.90], 3.61 Hz [1.99, 5.24] and 3.85 Hz [3.07, 4.62]; $p = 0.005$ and $p = 0.76$. **(E)** Median PSI of phase-tuned neurons, using each neuron's most strongly tuned spot. 0.182 [0.156, 0.208], 0.329 [0.290, 0.369] and 0.342 [0.265, 0.418]; $p < 0.001$ and $p = 0.70$. **(F)** Departure of preferred stimulation phases from uniformity (Kuiper's V minus the value expected by chance, as in Fig. 3F). 0.097 [0.016, 0.179], 0.111 [0.039, 0.183] and 0.276 [0.197, 0.356]; $p = 0.73$ and $p = 0.009$, exact two-sided Mann–Whitney tests.

Bars, mean across mice; error bars, 95% CI (t); points, individual mice.

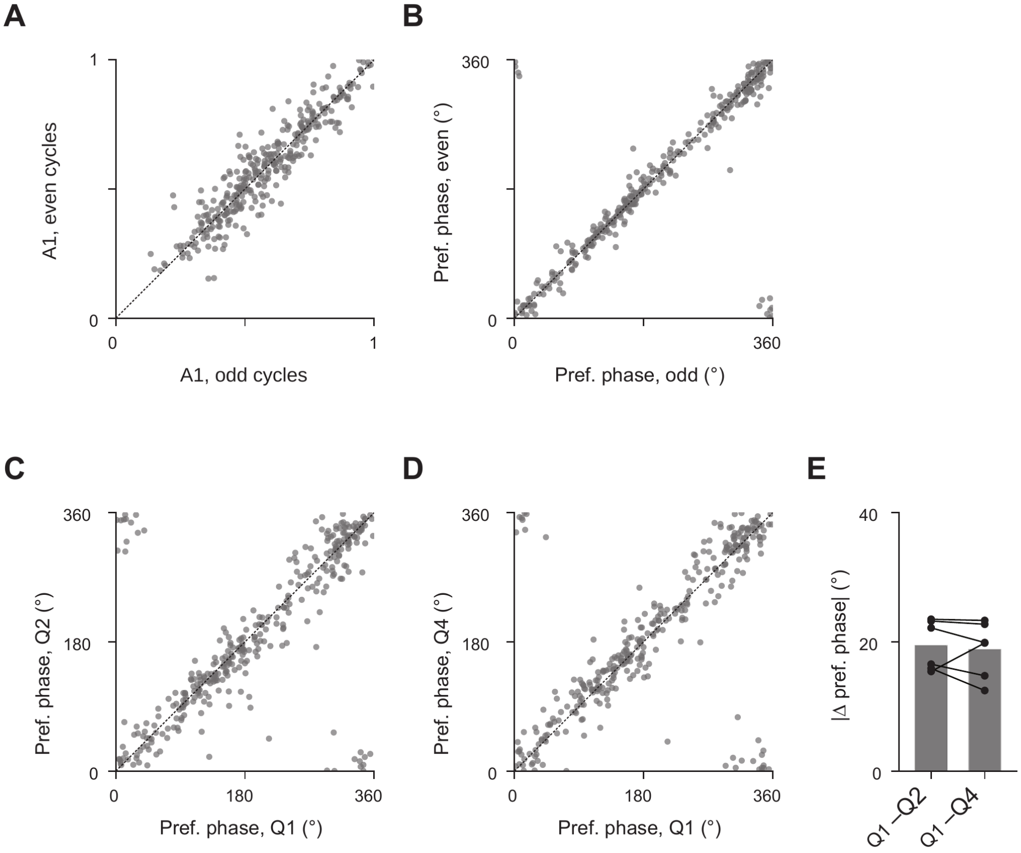


**Figure S6. Spontaneous phase preferences are stable across the recording.**

Spontaneous phase locking is the reference against which stimulus phase tuning is compared (Fig. 4). Each neuron's spontaneous preference is estimated from the whole recording, so it is a valid reference only if it stays constant across the recording. We tested this in two ways. Splitting the recording into interleaved odd and even respiratory cycles measures how reliably A1 and preferred phase are estimated, with no opportunity for drift. Comparing quarters of the recording then separates measurement noise from drift: the first and second quarters are adjacent and set the noise floor for a quarter of the data, and the first and last quarters are the furthest apart in time. If preferences drifted, the first-to-last difference would exceed the first-to-second difference.

**(A)** A1 computed from odd versus even respiratory cycles (Pearson $r = 0.942$ [95% CI 0.907, 0.962]). **(B)** Preferred phase from odd versus even cycles. Mean absolute difference, 9.3° [7.2, 11.4]; median, 6.2°. **(C)** Preferred phase in the first versus second quarter of the recording, an estimate of measurement noise. Mean absolute difference, 19.7° [16.1, 23.4]; median, 13.0°. **(D)** Preferred phase in the first versus last quarter, a test for drift. Mean absolute difference, 19.1° [15.4, 22.9]; median, 14.5°. **(E)** Mean absolute difference in preferred phase between the first and second quarters and between the first and last quarters, per mouse. First-to-last minus first-to-second, −0.6° [−3.4, 2.7]; smaller in 5 of 6 mice ($p = 0.44$, Wilcoxon signed-rank test across mice). Preferences changed no more between the most distant quarters than between adjacent ones, so they did not drift beyond measurement noise. Chance is 90°.

Phase-locked control PCx neurons ($n = 341$ of 519, 6 mice). Bars, mean across mice; points and lines, individual mice. Dashed lines, identity. Confidence intervals, two-stage bootstrap over mice and then neurons (2,000 resamples).

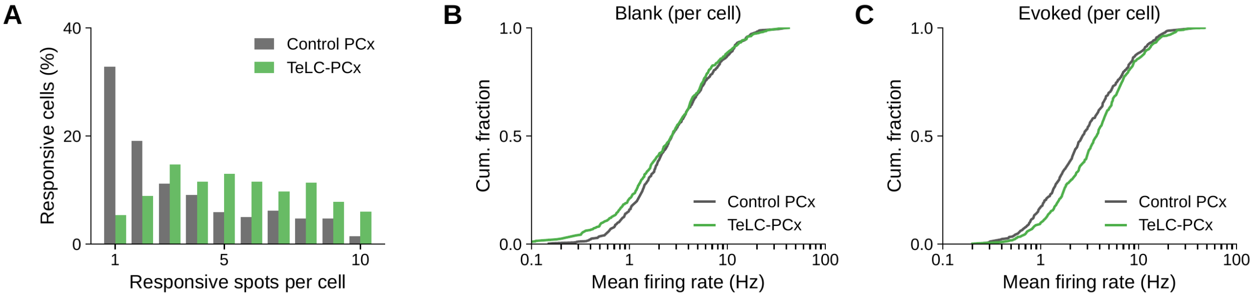


**Figure S7. Responsiveness of control and TeLC-PCx neurons.**

TeLC silences the output of PCx principal neurons, removing recurrent excitation and the feedback inhibition it recruits, while sparing input from the OB and feedforward inhibition. TeLC-PCx neurons were more responsive to spot stimulation than control neurons (fig. S5A and B). This figure shows whether that reflects responses to more inputs, a change in baseline firing, or both.

**(A)** Number of spots that evoked a response in each responsive neuron, as a percentage of responsive neurons. Median, 2 spots (control) and 5 spots (TeLC); mean per mouse, 3.4 and 5.4 spots ($p = 0.002$, exact permutation of mouse labels, 924 arrangements). **(B and C)** Cumulative distributions of mean firing rate per neuron on blank (B) and stimulation (C) trials. Blank: control, mean 4.71 Hz (median 2.72 Hz); TeLC, 4.54 Hz (2.72 Hz); per-mouse means did not differ ($p = 0.96$). Stimulation: control, 4.61 Hz (2.69 Hz); TeLC, 5.46 Hz (3.73 Hz); $p = 0.31$ for per-mouse means and $p = 0.14$ for per-mouse medians. Baseline firing was unchanged in TeLC-PCx, so the increase in responsiveness reflects responses to more inputs rather than higher spontaneous rates.

Control PCx, 1,151 responsive pairs of 5,190 (341 of 519 neurons, 6 mice); TeLC-PCx, 2,882 of 5,510 (537 of 551 neurons, 13 recordings in 6 mice).

Í
